# The bioactive form of the herbicide clomazone stabilises a closed yet dynamic architecture in its target enzyme 1-deoxy-D-xylulose 5-phosphate synthase

**DOI:** 10.64898/2026.12.17.774788

**Authors:** Zhen Liu, Maya Pandya, Nicholas Mulholland, Christian G. Noble, Stephen P. Muench, Frank Sobott, Alexander L. Breeze

**Affiliations:** Astbury Centre for Structural Molecular Biology and School of Molecular and Cellular Biology, University of Leeds, Leeds, LS2 9JT, UK; Syngenta, Jealott’s Hill International Research Centre, Berkshire, RG42 6EY, UK; Astbury Centre for Structural Molecular Biology and School of Biomolecular Sciences, University of Leeds, Leeds, LS2 9JT, UK; Sygnature Discovery, Bio City, Pennyfoot St, Nottingham NG1 1GR, UK

## Abstract

Clomazone is a widely used agricultural herbicide that targets a pathway present in plants and bacteria but absent from humans. Using a combination of NMR spectroscopy, molecular docking, mutagenesis, and hydrogen-deuterium exchange mass spectrometry, we establish how clomazone’s bioactive metabolite, 5-ketoclomazone, binds to and inhibits its target enzyme 1-deoxy-D-xylulose 5-phosphate synthase. Contrasting with previous reports, our results demonstrate that following hydrolysis to a ring-opened form, 5-ketoclomazone binds to the same site as the product 1-deoxy-D-xylulose-5-phosphate and exhibits partial competitive behaviour. NMR-guided docking, corroborated by mutagenesis, reveals that the inhibitor interacts with two highly conserved arginine residues. Mass spectrometry data show that the inhibited enzyme is stabilized in a closed yet dynamic conformational state, in contrast to the product-bound form, in which the active-site loops are open and disordered. Collectively, these data provide mechanistic insight that may guide the development of improved herbicidal or antibacterial agents.

## Introduction

Weeds pose a major threat to global agricultural productivity, and traditional herbicides have created persistent challenges: notably, the rapid emergence of herbicide resistance and increasing concerns regarding environmental safety (1–4). Clomazone, discovered by FMC Corporation (USA) in 1979 (5), is a selective, broad-spectrum, pre-emergence herbicide widely used for grass and broadleaf weed control (Fig. 1A). It induces bleaching in plant seedlings by inhibiting the biosynthesis of chloroplast-associated terpenoids, including chlorophyll, carotenoids, and tocopherols in higher plants and algae (6). Extensive efforts have been made to identify the molecular target of clomazone within the isoprenoid biosynthetic pathway (7, 8), but these attempts were unsuccessful until the discovery of the alternative methylerythritol phosphate (MEP) pathway for isoprenoid precursor formation. Ferhatoglu and Barrett (6) and Mueller et al. (9) demonstrated that neither clomazone nor its metabolite 5-hydroxyclomazone inhibited chloroplastic isoprenoid synthesis. However, 5-ketoclomazone (5-KC), a metabolite generated within plants and bacteria (10, 11), exhibited inhibitory activity against 1-deoxy-D-xylulose 5-phosphate synthase (DXS; sometimes also abbreviated DXPS), the first and rate-limiting enzyme in the MEP pathway. Matsue et al. (12) further showed that the inhibitory effect of 5-KC on bacterial growth could be reversed by supplementation with 1-deoxyxylulose (DX), strongly implicating DXS as the physiological target of 5-KC.

**Figure 1.**
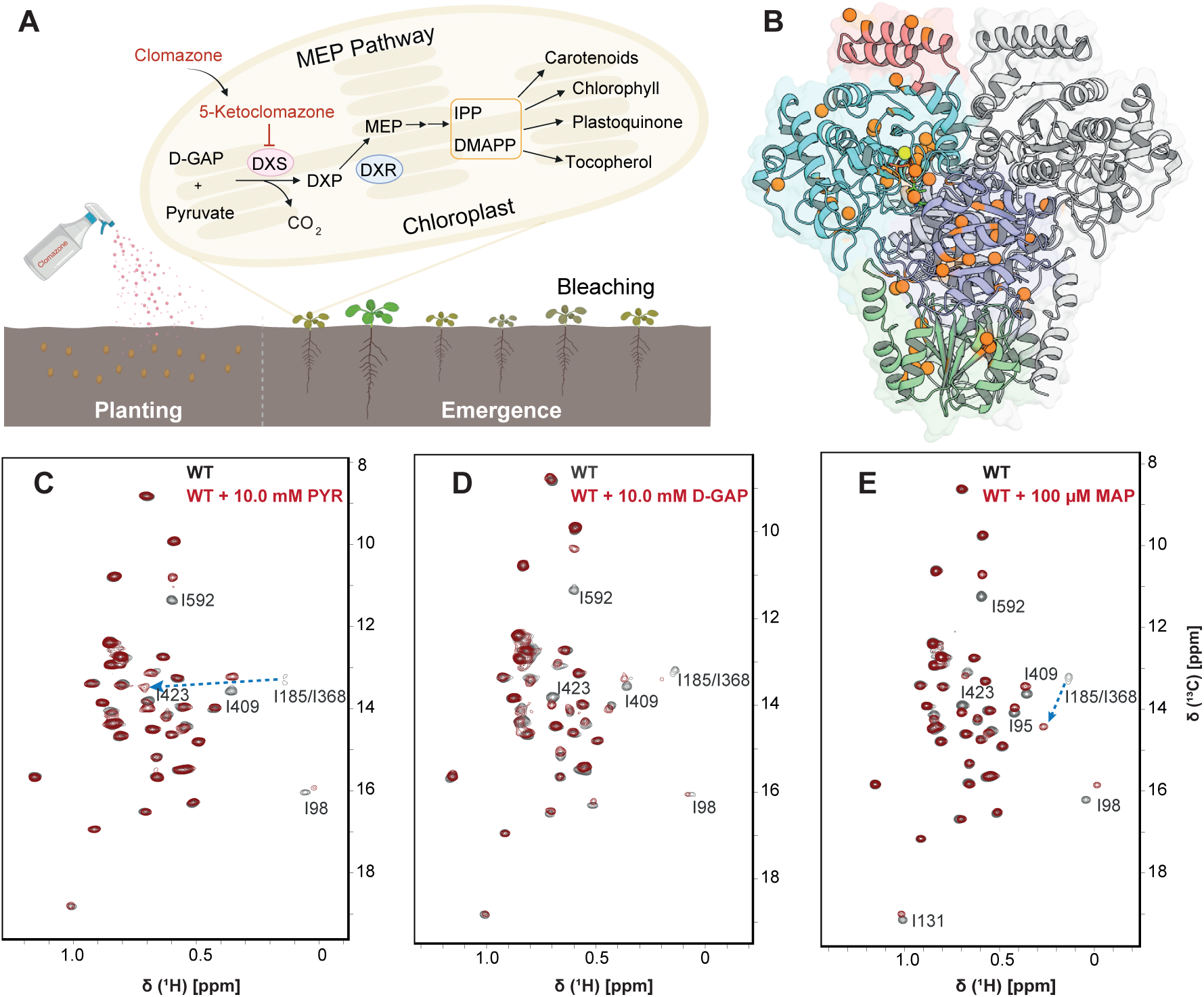
Inhibition mechanism of clomazone, alongside substrate- and MAP-binding NMR spectra of E. coli DXS. (**A**) Schematic representation of the inhibitory mechanism of clomazone. Clomazone is applied at the pre-emergence stage and is converted to 5-KC by the organism. By targeting DXS in the MEP pathway, 5-KC blocks the biosynthesis of chlorophyll and carotenoids, leading to bleaching of plant seedlings. (**B**) Chai 1-predicted homodimeric structure of *E. coli* DXS with cofactors TPP and Mg^2+^, which displays a RMSD of 0.56 compared to the crystal structure PBD: 2O1S. Domains I, II, and III are coloured cyan, blue, and green, respectively. The active site lies at the interface between domains I and II, where the Mg^2+^ and TPP are coloured in yellow and green, respectively. The disordered region in the crystal structure is highlighted in salmon. The δ_1_-methyl groups of isoleucine are coloured in orange. The second subunit is shown in pale grey. (**C-E**) Overlay ¹H–¹³C TROSY-HMQC NMR spectra (950 MHz) of Wild Type *E. coli* DXS with and without ligands. The apo spectrum (black) was acquired using 100 µM DXS. (**C**) Pyruvate binding spectrum (10 mM pyruvate, 100 µM DXS) showing slow-exchange splitting. Peaks of I185/I368 shift to the centre of the spectrum (¹H 0.7 ppm, ¹³C 13.5 ppm). (**D**) D-GAP binding spectrum (10 mM D-GAP, 100 µM DXS), also exhibiting slow-exchange behaviour. (**E**) MAP binding spectrum (100 µM MAP, 100 µM DXS). MAP, a substrate-mimicking covalent inhibitor, induces substantial movement of I185 and perturbs residues near the active site (I98, I185/I368, I409, I423, I592).

DXS is a thiamine pyrophosphate (TPP)-dependent enzyme that converts pyruvate and D-glyceraldehyde 3-phosphate (D-GAP) into 1-deoxy-D-xylulose 5-phosphate (DXP) with the release of CO₂. The final products of the MEP pathway, IPP and DMAPP, serve as essential precursors for a wide range of metabolites (Fig. 1A) (13). Thus, inhibition of DXS disrupts multiple metabolic branches, amplifying the physiological impact of DXS-targeting herbicides.

Because DXS is present in plants, algae and some bacteria but absent in humans (13), clomazone and its derivatives offer the potential for a favourable mammalian safety profile. Moreover, their unique mode of action makes them valuable tools for combating herbicide resistance (14). Recently, bixlozone (Isoflex^TM^), a clomazone analogue containing an additional chlorine atom on the benzene ring, received regulatory approval in the European Union (15), underscoring continued interest in this herbicide class. Nevertheless, clomazone-type herbicides suffer from drawbacks such as drift and limited application scope (16). To guide the development of improved herbicidal agents, a detailed understanding of the molecular interactions between 5-KC and DXS is essential. Previous kinetic studies (12) suggested that 5-KC behaves as an uncompetitive inhibitor with respect to pyruvate and as a mixed or non-competitive inhibitor with respect to D-GAP, implying that it binds to an unidentified, potentially allosteric, site distinct from the canonical active site. However, the precise binding location of 5-KC has remained unknown.

DXS functions as a homodimer, with each subunit comprising three domains (17) (Fig. 1B). Compared with structural homologues such as transketolase (TK) and the E1 subunit of pyruvate dehydrogenase (PDH), DXS exhibits a distinct domain arrangement: domain I is positioned above domains II and III within the same monomer, and the active site is formed at the interface between domains I and II. In contrast, the active sites of TK and PDH are formed by domain I of one subunit and domain II of the partner subunit. Despite these architectural differences, DXS enzymes from plants and bacteria share high structural similarity. A number of X-ray crystallographic and cryo-electron microscopy (cryo-EM) (18, 19) structures have been reported over the past two decades; however, attempts to obtain either co-crystal or cryo-EM structures of DXS in complex with 5-KC have been unsuccessful.

In this study, we employed methyl-transverse relaxation-optimised (TROSY) NMR spectroscopy, HDX-MS (hydrogen-deuterium exchange mass spectrometry), and molecular docking to elucidate the binding site and mechanism of 5-KC. Because *E. coli* DXS is a large protein for conventional amide-based NMR analysis, we focused on isoleucine δ_1_-methyl group probes, which are typically buried within the hydrophobic core and therefore highly sensitive to local structural perturbations due to ligand binding (20, 21). These methyl groups also provide favourable sensitivity and resolution due to their three rapidly rotating equivalent protons. The NMR data suggested, similar to the product DXP, 5-KC induced chemical shift perturbations on isoleucines adjacent to the active site, most notably at I324, with a dissociation constant of approximately 150 μM. NMR-guided docking suggested that 5-KC (in its open hydroxamate form) interacts with two highly conserved arginine residues, R420 and R478, a prediction validated by mutagenesis and competitive binding assays. HDX-MS revealed a cooperative interplay between ligand binding and conformational change within the same peptide segment. Overall, we conclude that 5-KC promotes a closed conformational state that features degrees of localised disorder, whereas DXP promotes opening and wider disorder of the active-site loops. These findings reveal the molecular determinants governing 5-KC selectivity and broad-spectrum inhibition of DXS, and may assist the development of next-generation inhibitors for herbicidal and antimicrobial applications.

## Methods

### Protein Expression and Purification

*Escherichia coli* BL21 (DE3) cells transformed with pET24a encoding wild-type or mutant *E. coli* DXS bearing an N-terminal hexahistidine tag were grown at 37 °C in LB medium. Protein expression was induced with 0.1 mM IPTG at an OD_600_ of 0.8, followed by incubation for 18 h at 16 °C before harvesting by centrifugation (5000 g, 10 min, 4 °C). Cell pellets were resuspended in 20 mM Tris-HCl (pH 8.0) containing 250 mM NaCl, 2 mM MgCl₂, 0.5 mM TPP, 5 mM DTT, EDTA-free protease inhibitors, Benzonase, and lysozyme (1 mg mL⁻¹), and incubated on ice for 30 min prior to sonication. Lysates were clarified by centrifugation (19,000 g, 40 min, 4 °C), filtered (0.45 µm), and applied to a HisTrap HP column equilibrated in the same buffer. After washing with buffer consisting of 50 mM Tris-HCl (pH 8.0), 100 mM NaCl, 2 mM MgCl₂, 0.5 mM TPP, 5 mM DTT, and 70 mM imidazole, DXS was eluted with the same buffer containing 200 mM imidazole. The eluate was desalted using a PD-10 column equilibrated in 50 mM Tris-HCl (pH 8.0), 100 mM NaCl, 2 mM MgCl₂, 0.5 mM TPP, and 5 mM DTT, then concentrated using a 30 kDa MWCO centrifugal filter. For HDX-MS, the concentrated protein was further purified by size-exclusion chromatography on a HiLoad 16/600 column equilibrated in the same desalting buffer. Fractions corresponding to the homodimer were pooled and concentrated to 6-10 mg mL⁻¹. Protein concentrations were determined by absorbance at 280 nm in 6 M guanidinium chloride using a predicted molar extinction coefficient of 47,080 M⁻¹ cm⁻¹. Samples were flash-frozen in liquid nitrogen and stored at −80 °C. Protein identity, integrity, and activity were confirmed by ESI-TOF MS, CD spectroscopy, and a coupled spectrophotometric assay.

### Ile δ_1_-^13^C-Labelled *E. coli* DXS Protein Purification

The same *E. coli* -strain and plasmid were used for production of [U-^15^N,^2^H; Ile δ_1_-^13^C]-labelled DXS, except cells were grown in M9 minimal medium supplemented with kanamycin (50 µg mL⁻¹), ¹⁵N-ammonium chloride, and ²H-glucose in D₂O. Once the culture reached an OD_600_ of 0.6, it was supplemented with 70 mg L⁻¹ ¹³CH₃-α-ketobutyric acid and incubated for 1h prior to inducing protein expression with 0.1 mM IPTG. (22). Following incubation for 18 h at 16 °C, the cells were harvested. Cell lysis and purification using a HisTrap HP column followed the procedures described above. The protein was desalted into buffer containing 50 mM Tris-HCl (pH 8.0), 100 mM NaCl, 2 mM MgCl₂, 0.5 mM TPP, 5 mM DTT, 0.02% (w/v) sodium azide, 0.1 mM EDTA, and 5% D₂O, concentrated, and stored at −80 °C.

### Site-Directed Mutagenesis

Single-site variants R420A and R478A were generated using Q5 high-fidelity DNA polymerase. PCR conditions were: 98 °C for 30 s; 25 cycles of 98 °C for 10 s, 61–73 °C for 20 s, and 72 °C for 4 min; followed by a final extension at 72 °C for 2 min. Below mutagenic primers were obtained from Integrated DNA Technologies. All constructs were verified by Sanger sequencing with Eurofins Discovery.

**Table 1.**
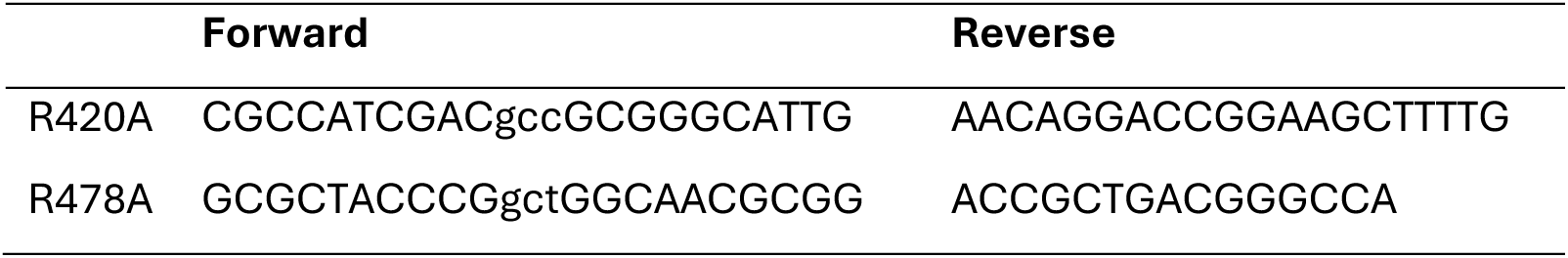
Primers for R420A and R478A.

### NMR Spectra Acquisition and Analysis

Unless otherwise specified, all protein samples, including wild-type and mutants, used in the NMR experiments were [U-^15^N,^2^H; Ile δ_1_-^13^C]-labelled. ¹H-¹³C SOFAST-HMQC spectra (23) of wild-type and mutant DXS (R478A or R420A) were acquired at 298 K using 50–200 µM protein on a 950 MHz Bruker Avance III HD spectrometer equipped with a cryoprobe. For ligand-binding studies, 50 µM or 100 µM DXS WT or its variants (50 µM R478A or R420A) were incubated with 10 mM pyruvate, 10 mM D-GAP, 100 µM methyl acetylphosphonate (MAP), or 1-5 mM DXP. To determine the dissociation constant (K_d_) for 5-KC, ¹H-¹³C SOFAST-HMQC spectra of *E. coli* DXS WT were collected in the presence of increasing concentrations of 5-KC (50, 100, 250, 500, 1000, and 1500 µM) to 50 µM protein. For competitive binding experiments, ¹H-¹³C SOFAST-HMQC spectra of 50 µM wild-type DXS were recorded in the presence of varying concentrations of 5-KC (250, 500, and 1500 µM), either alone or in combination with DXP (1 or 5 mM). NMR data were processed using NMRPipe (24) and analyzed with CcpNmr Version 3 (25, 26). Chemical shift differences (Δδ) were calculated using the equation:

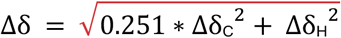

where Δδ_C_ and Δδ_H_ represent the chemical shift differences in carbon and proton dimensions.

5-Ketoclomazone (Echelon Biosciences, Cat. No. B-4101) was dissolved in DMSO-d_6_, D_2_O, or Tris_d_11_-HCl buffer (pH 8.0) containing 100 mM NaCl, 2 mM MgCl_2_, 0.5 mM TPP, and 5 mM DTT_d_10_ to a final concentration of 1 mg mL^-1^. ^1^H NMR spectra were recorded on a 950 MHz Bruker Avance III HD spectrometer. Subsequently, equimolar and/or two-fold molar equivalents of KOH were added to the NMR tubes containing DMSO-d_6_ or D_2_O. After a 5-min incubation, ^1^H NMR spectra were re-acquired accordingly. The spectra were analysed with MestReNova.

### Molecular Docking

Six NMR-observed residues (I98, I185, I324, I368, I409, and I423) were defined as active residues for molecular docking of 5-KC or DXP to DXS using HADDOCK 2.4 (27, 28). The initial DXS structure bound to TPP and Mg^2+^ was predicted using Chai-1 (29), yielding a high-confidence active-site model with a root-mean-square deviation (RMSD) of 0.56 Å relative to the crystal structure of *E. coli* DXS (PDB ID: 2O1S). Protein–ligand interactions were analysed using PLIP (30) and visualized in PyMOL.

### HDX-MS Data Collection and Analysis

HDX-MS experiments were performed using an automated LEAP HDX robot coupled to an M-Class Acquity UPLC and HDX Manager. Protein samples (10 µM) were equilibrated in 50 mM Tris-HCl (pH 8.0), 100 mM NaCl, 2 mM MgCl₂, 0.5 mM TPP, and 5 mM DTT. Ligand concentrations were selected to ensure a fractional protein saturation exceeding 80%. Accordingly, MAP was supplemented into the protein sample prior to labelling to yield a final concentration of 40 µM following 20-fold dilution, which was sufficient to maintain saturation given its high binding affinity (K_d_ ≈ 1∼6 μM). Similarly, low-affinity ligands were added to protein samples to give a final concentration of 800 µM (5-KC), 500 µM (pyruvate), 800 µM (D-GAP), 1000 µM (DXP) and maintained at the same concentration in both equilibration and labelling buffers. All conditions were assayed in triplicate. For labelling, 5 µL of protein was diluted into 95 µL deuterated buffer (pD 7.6) and incubated at 4 °C for 0.5, 5, or 30 min. Reactions were quenched by mixing with an equal volume of quench buffer (2 M guanidine, TFA, pH 1.5) to yield a final pH of ∼2.5 at 4 °C. Quenched samples (50 µL) were digested online using an immobilized pepsin column at 20 °C and trapped on a C18 pre-column for 3 min. Peptides were separated on a C18 analytical column using a 0–40% acetonitrile gradient over 7 min at 40 µL min⁻¹ at 0 °C. Mass analysis was performed on a Synapt G2-Si instrument using HDMSE and DRE modes. Peptides were identified using PLGS 3.0.2 and curated in DynamX 3.0.0 with the following thresholds: minimum intensity 1000, minimum products per amino acid 0.3, maximum peptide length 25 residues, and maximum mass error 10 ppm. Peptide deuterium uptake was calculated using the intensity-weighted centroid mass of the isotopic envelope in DynamX. Woods’ plots were generated using Deuteros 2.0 (31) and, in case of bimodal behaviour, deconvolution was performed with pyHXExpress (32).

### Sequence Alignment

Amino acid sequences of DXS from 15 plant or bacterial species were retrieved from the NCBI Protein Database (https://www.ncbi.nlm.nih.gov/protein/) and UniProtKB (https://www.uniprot.org/). Multiple sequence alignments of these 15 full-length DXS protein sequences were performed with T-Coffee and visualized using Jalview 2.11.

## Results

### NMR Spectrum Assignment and Ligand Binding

A total of 35 well-dispersed resonances were observed in the isoleucine δ_1_-methyl HMQC TROSY NMR spectrum, corresponding to 38 isoleucine residues within a single DXS subunit (Fig. 1B). Resonance assignments were achieved unambiguously through single-site mutagenesis and further validated by 3D HMQC-NOESY experiments, and will be reported elsewhere. Collectively, the assigned methyl probes span the full structural framework of DXS, enabling sensitive detection of perturbations arising from both active-site interactions and conformational changes in remote regions. Next, we acquired the ligand-bound NMR spectra (including substrates, product, and inhibitors) by titrating ligands separately into the protein sample. Both substrates (pyruvate and D-GAP) exhibited slow-exchange behaviour on the NMR chemical shift time scale (k_ex_ << Δδ) that resulted in disappearance of free-state resonances alongside appearance of new, bound-state resonances at increasing ligand concentrations. Relatively high ligand concentrations (10 mM) were used to approach saturation. Pyruvate and D-GAP (Fig. 1C and D) induced chemical shift perturbations (CSPs) at residues around the active site, e.g. I98, I185/I368, I409, I423, and I592. As I409 is contributed by the adjacent subunit, its involvement demonstrates that the homodimeric interface is integral to active-site organization and indispensable for DXS function. Residue I592 CSPs were largely confined to the carbon dimension, which might be caused by changes in the mean χ_2_ angle distribution of the isoleucine side chain (33). Pyruvate binding caused a pronounced shift of I185/I368 to the centre of the spectrum (δ_C_ 13.5 ppm, δ_H_ 0.72 ppm), suggestive of substantial active-site rearrangement (Fig. S3). In contrast, I185 and I368 became too broadened to detect upon D-GAP binding, which might be explained by conformational exchange in the bound state on an intermediate (μs-ms) time scale. MAP, a substrate mimic that forms a covalent adduct with TPP, produced perturbations at the same six residues and shifted I185 to a less shielded position (δ_C_ 14.4 ppm, δ_H_ 0.27 ppm, Fig.S4). These results are in agreement with the crystal structures of DXS that showed disordered-to-ordered rearrangements of loop I183-199 upon ligand binding (PDB 2O1X, 6OUV, and 6OUW) (17, 18). In addition to perturbing residues near the active site, the product DXP induced peak splitting of I324 at concentrations of 10 mM (Fig. 2A), perhaps suggestive of inducing two alternative, slowly-exchanging conformations.

**Figure 2.**
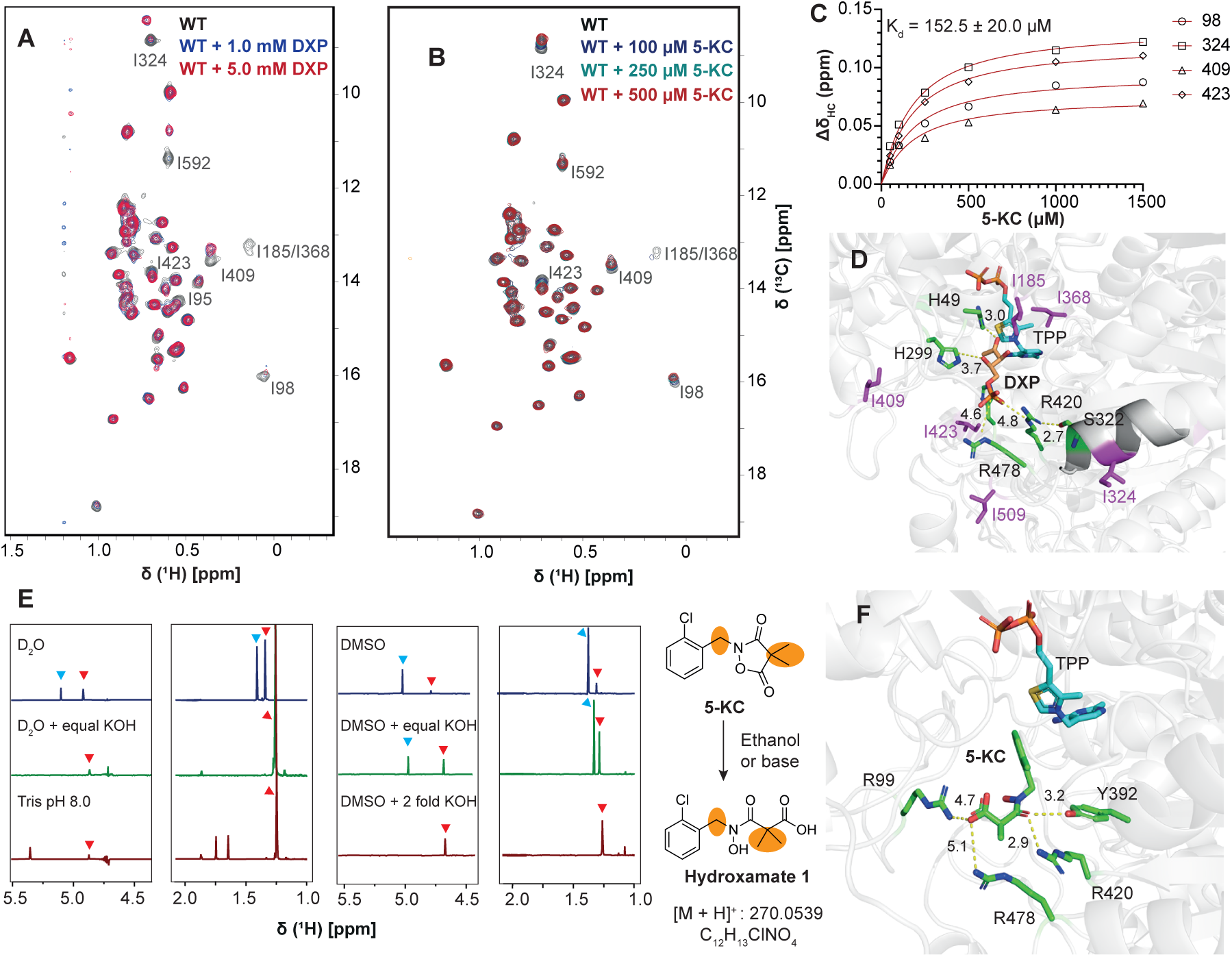
NMR spectra and molecular docking analyses of 5-KC and DXP, along with their binding to DXS. ¹H–¹³C TROSY-HMQC NMR spectra (950 MHz) showing (**A**) titration of 1 mM and 5 mM product DXP to 50 µM DXS displaying perturbations at I98, I185/I368, I409, I423, and I592, as well as splitting of I324; and (**B**) 100, 250 and 500 µM 5-KC titrated into 50 µM DXS. The perturbation pattern resembles that of DXP except for I592. Fast-exchange behaviour enabled affinity determination. (**C**) Titration curve of 5-KC (50 µM–1.5 mM) into 50 µM DXS. CSP values were calculated using equation

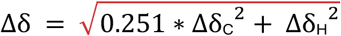

considering the gyromagnetic ratio of proton and carbon. The curve was fitted in Prism 10 using nonlinear regression with protein depletion. (**D**) HADDOCK docking model of DXP with NMR CSP data. The phosphate of DXP formed salt bridges with the side chains of R420 and R478 leading to the perturbations of nearby isoleucine (purple). The perturbation of I324 might arise because the interaction of DXP and R420 affects the local environment of the *α*-helix bearing S322 and I324. (**E**) ^1^H NMR spectra (950 MHz) showing transformation of 5-KC (1 mg/mL) to ring-open form hydroxamate 1 in alkaline conditions. (**F**) HADDOCK docking model of 5-KC with NMR CSP data. R420 and R478 form ionic hydrogen bond/salt bridge interactions with hydroxamate 1.

Titration of the inhibitor 5-KC into NMR samples of DXS resulted in perturbations to residues I98, I185/I368, I324, and I423, which are all in relative proximity to the active site. In contrast to the slow-exchange behaviour observed for substrates and product, the fast-exchange (k_ex_ >> Δδ) behaviour seen on 5-KC binding allowed us to determine a dissociation constant of 152.5 ± 20 µM to apo DXS (Fig. 2B and C). The shared perturbation of I324 by both DXP and 5-KC suggested that interactions involving the phosphate-binding region—particularly R420, which hydrogen-bonds with S222—alter the local environment of the helix containing I324 (Fig. 2D). These observations motivated subsequent molecular docking analyses.

### 5-Ketoclomazone Spontaneously Converts to a Ring-Opened Hydroxamate Form

Previous studies have shown that 5-KC is chemically unstable in aqueous solution (34, 35), undergoing spontaneous rearrangement and hydrolysis. To determine the predominant species under our experimental conditions, we conducted analysis of 5-KC in DMSO, D_2_O and Tris buffer (pH 8.0) by ¹H NMR spectroscopy and high-resolution mass spectrometry (HRMS). In comparison with DMSO where the closed isoxazolone form dominates, both the closed and open form were detectable in D_2_O, and the HRMS results (Fig. S8) of the open form suggested a molecular formula of C_12_H_14_ClNO_4_ indicating that it is a hydrolysis product: hydroxamate 1 (Fig. 2E). However, in either Tris buffer or DMSO adjusted to mildly alkaline conditions by adding two-fold molar equivalents of KOH, the compound was observed exclusively in its open hydroxamate form in both ¹H NMR analyses, indicating that the ring-opened form is strongly favoured in basic solutions, including under conditions used for our protein NMR binding studies (pH 8.0). This behaviour is also reflected in the practical observation that diluting 5-KC into Tris buffer (final concentration ∼11 mM) initially produced a transient white precipitate that subsequently dissolved within minutes, consistent with rapid conversion to the more soluble hydroxamate form. On this basis, hydroxamate 1 was assumed to be the dominant active form *in vivo* and used in all subsequent molecular docking analyses.

### Molecular Docking Reveals Two Key Arginine Residues

Molecular docking was performed using HADDOCK 2.4, with six NMR-derived residues defined as active residues to guide ligand placement. The protein structure with TPP and Mg^2+^ was generated using Chai 1, which provided a high-confidence model of the DXS active site. Docking results (Fig. 2F) revealed that although the benzene ring of hydroxamate 1 adopted multiple orientations within the binding pocket, the carbonyl and deprotonated hydroxamate oxygen atoms consistently positioned themselves to form hydrogen-bond or salt-bridge interactions with R420 and/or R478. These interactions align closely with our NMR-based hypothesis that interacting with R420 causes perturbation of residue I324. Importantly, ring opening of the isoxazole exposes a negatively charged carboxylate, which complements the positively charged guanidinium groups of the two conserved arginine residues. This electrostatic and steric complementarity mirrors the interaction pattern observed for DXP, whose phosphate group is similarly anchored by R420 and R478 (36). Together, these findings support a unified model in which this arginine pair functions as a general anion-recognition module within the DXS active site.

### Replacement of R420 and R478 Abolishes 5-KC Binding

As illustrated in Fig. 3A, replacing arginine 420 with alanine induced a significant NMR CSP in residue I324, confirming our previous hypothesis. Slight perturbations in I185/I378, I409, and I423 suggest that the R420A mutant maintains a stable homodimeric structure. Similar perturbations were observed in the spectra of R478A (Fig. S11), indicating that the perturbation of I324 arises from cooperative interactions between arginines 420 and 478. To evaluate how these mutations affect ligand recognition, we next acquired pyruvate, D-GAP, DXP, and 5-KC binding NMR spectra for each mutant (Fig. 3B). The results revealed marked alterations in substrate and product interactions. Pyruvate binding was attenuated in both mutants, yet each retained the capacity to bind and convert pyruvate to acetate (37). Product formation was qualitatively indicated by the enhanced t₁-noise stripe at ∼1.9 ppm (^1^H) in the HMQC spectrum (Fig. S12-14), arising from the growing intensity of the unlabelled (natural abundance) acetate resonance. Binding of D-GAP and DXP was even more severely compromised (Fig. S15-16). Only minimal movements of I592 and I409 were observed, even at concentrations up to 5 or 10 mM, respectively, demonstrating a dramatic loss of affinity for both compounds. These findings are consistent with previous kinetic studies showing that although R420A and R478A retain some catalytic competence, their reaction profiles no longer follow Michaelis–Menten kinetics, reflecting disrupted substrate recognition and altered active site dynamics (36). Most strikingly, 5-KC failed to bind to either mutant at concentrations up to 2 mM (Fig. 3B and Fig. S11). The complete loss of detectable interaction demonstrates that both R420 and R478 are essential for 5-KC recognition, in agreement with the docking model and the electrostatic complementarity between the hydroxamate carboxylate and the conserved arginine pair.

**Figure 3.**
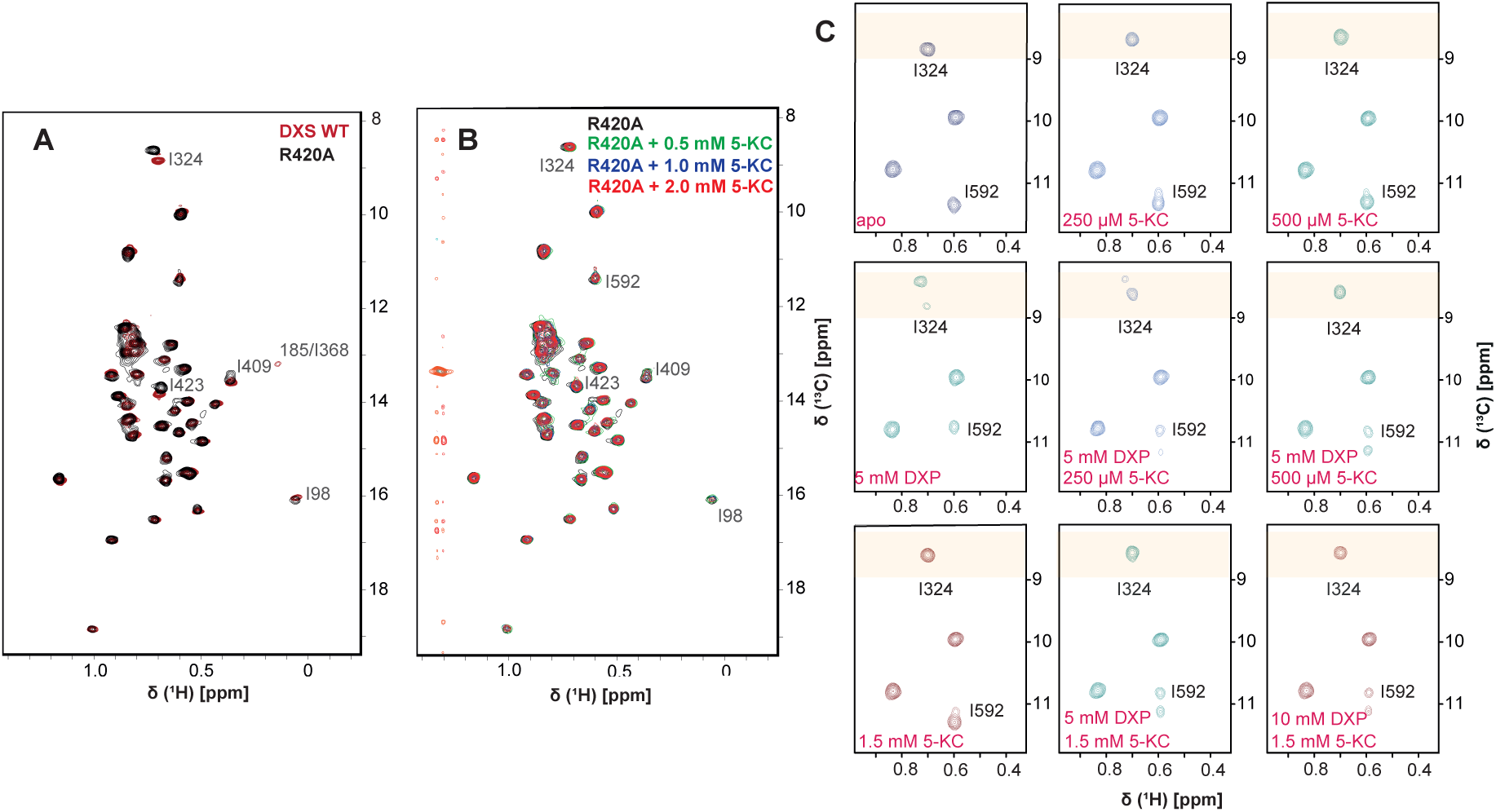
Effects of R420A and R478A mutations on 5*-*KC binding and competition with DXP. (**A**) Overlaid ¹H–¹³C TROSY-HMQC NMR spectra (950 MHz) of 50 µM R420A (black) and 50 µM wild-type DXS (red). Mutation induces significant perturbation at I324 and mild perturbations at active-site residues. R478A exhibits a similar spectrum to that of R420. (Fig. S1) (**B**) Overlaid 5-KC binding spectra for R420A (green: 0.5 mM; blue: 1 mM; red: 2 mM). 5-KC fails to bind either mutant even at 2 mM (spectra for R478A are shown in Fig. S11). (**C**) Enlarged ¹H–¹³C TROSY-HMQC NMR spectra (950 MHz) acquired on 50 µM wild-type DXS in the absence and presence of varying concentrations of DXP and/or 5-KC. The spectra were acquired after mixing the ligands with DXS for 30 min. Titration with 5-KC (250-500 µM) induces chemical shift perturbations at residue I324 while leaving I592 unperturbed, whereas DXP (5 mM) induces peak splitting of I324 alongside chemical shift displacement of I592. In the presence of 5 mM DXP, increasing concentrations of 5-KC (250-500 µM) attenuate and ultimately eliminate the upper ‘doublet’ component of I324. Conversely, in the presence of 1.5 mM 5-KC, DXP titration (5-10 mM) fails to induce chemical shift perturbations at I324 yet retains the capacity to induce peak splitting at I592.

### 5-KC Binds Competitively with Product DXP

As outlined above, interactions involving R420 and R478 modulate the chemical environment of I324’s δ_1_-methyl group. Coupled with its distinct perturbation behaviours (slow-exchange splitting in the presence of DXP and fast-exchange shifting upon 5-KC binding), this methyl group is an exceptionally sensitive probe for monitoring ligand interactions with the enzyme. Therefore, we performed a series of competitive NMR titrations designed to track changes in the I324 resonance under mutually exclusive and/or co-binding conditions. As shown in Fig. 3C, titration with 5-KC alone produced a smooth, concentration-dependent shift of the I324 peak without affecting I592, consistent with fast-exchange binding. In contrast, 5 mM DXP induced clear slow-exchange splitting of I324 together with a pronounced shift of I592, reflecting its engagement with both the phosphate binding region and the catalytic centre. When 5-KC was titrated into DXS pre-saturated with 5 mM DXP, the upper I324 peak gradually diminished in intensity and disappeared entirely at concentrations greater than 500 µM 5-KC, indicating that 5-KC can displace DXP from the I324 reporting environment. Conversely, when the enzyme was pre-equilibrated with 1.5 mM 5-KC, subsequent addition of DXP up to 10 mM failed to perturb I324, although splitting at I592 was still observed, which may demonstrate that DXP can additionally bind elsewhere but no longer accesses the I324 associated site. Together, these reciprocal titration behaviours demonstrate that 5-KC and DXP compete for at least part of the same binding region, with 5-KC exhibiting higher affinity than DXP under the conditions tested. These findings provide a mechanistic explanation for the mixed and partially competitive inhibition patterns and reinforce the conclusion that 5-KC engages the active site arginine pair that also coordinates the phosphate group of DXP.

### 5-KC Induces a Protection Pattern Similar to MAP

To investigate the effects of 5-KC on DXS dynamics and to identify potential binding sites, we utilized HDX-MS to monitor the exchange of backbone amide protons with solvent deuterons (38). Because pyruvate, D-GAP, DXP, and 5-KC exhibit lower binding affinities or are susceptible to enzymatic conversion, their concentrations were supplemented in both the equilibration and labelling buffers to maintain saturation (>80%). In contrast, MAP binding assays were conducted using standard protocols due to its higher affinity (39). Differences in deuterium uptake were calculated by comparing the ligand-bound states against the apo state.

HDX-MS analysis of the apo state demonstrated that fast deuterium uptake predominantly occurred within the active site region, consistent with the localized conformational flexibility or disorder required for catalysis (Fig. 4). Comparative profiling revealed that three peptides 41–59, 183–199, and 278–298, located adjacent to the active site, experienced marked changes in their protection patterns upon ligand binding (Fig. 5A-F). Of all the compounds tested, the product DXP showed the highest level of deprotection in these peptides at the earliest time point (Fig. 5A-B). indicating a predominantly open conformation where deuterium uptake is already largely complete after 30 sec. As shown in Fig. 5G-I, substrates (pyruvate and D-GAP) displayed a more complex pattern: early-time point deprotection followed by protection at later time points. The behaviour shown by these three compounds (pyruvate, D-GAP, DXP) is characteristic of an open or dynamic conformational state, in which the active-site loops disengage from the catalytic centre to facilitate product release. This is in contrast with the pattern induced by 5-KC, which closely resembled that observed for MAP (Fig. 5C-F, later time point shown): no deprotection observed throughout the time course and slower deuterium uptake compared with the apo state, implying relative protection. Notably, both these compounds also produced mild protection in peptide 416–437, a segment containing the critical R420 residue. This similarity strongly supports the conclusion that 5-KC binds within or adjacent to the canonical active site. Moreover, at an extended incubation time point (30 min), MAP maintained pronounced, sustained protection across all three regions. Conversely, 5-KC binding exhibited more moderate protection as seen by the increased deuterium uptake after 30 min, which is only marginally lower than in the apo state (Fig. 5G-I and Fig. S18-22).

**Figure 4.**
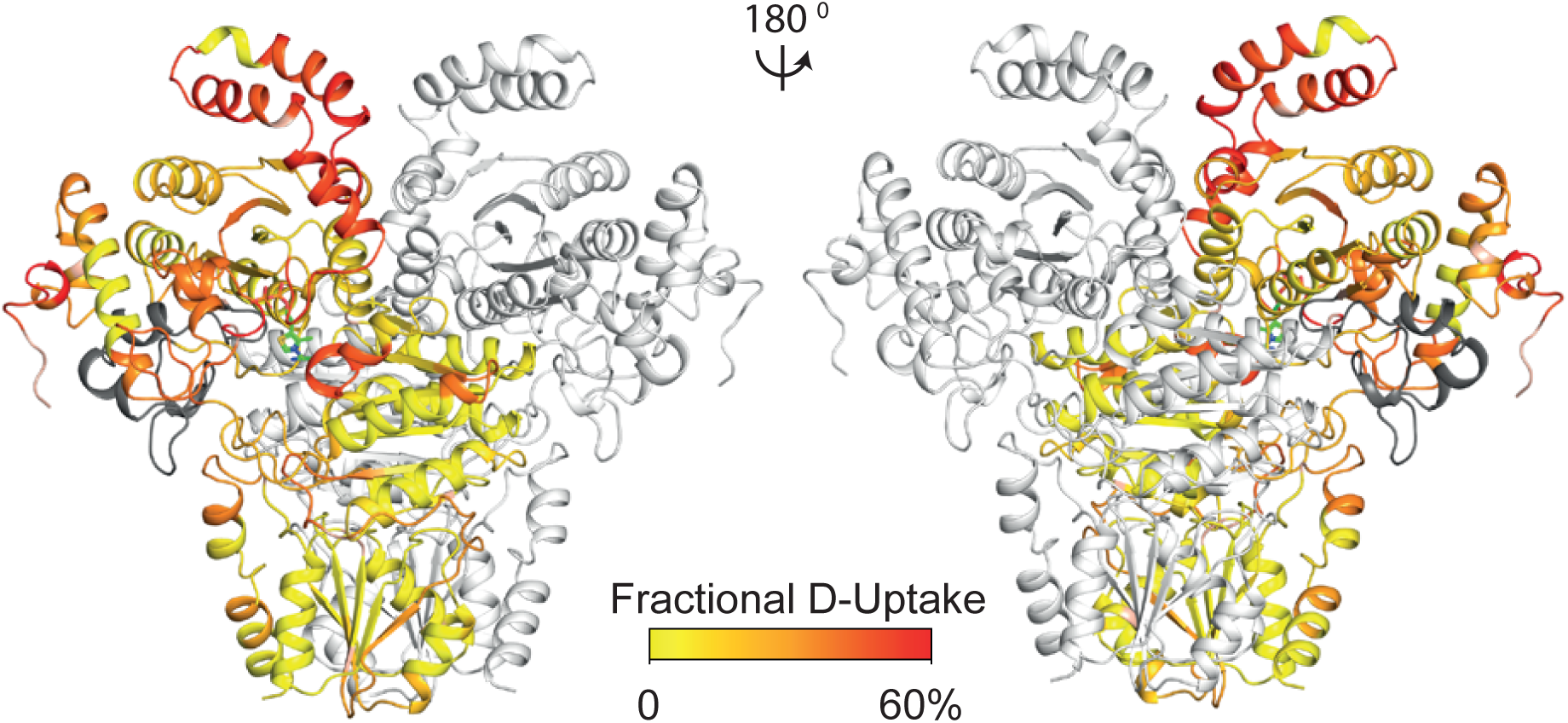
Deuterium uptake profile of *E. coli* DXS WT determined by HDX-MS. Fractional deuterium uptake at 30 min for DXS WT mapped onto one subunit of the Chai-1–predicted DXS structure. Dark grey regions indicate lack of peptide coverage. The TPP cofactor was coloured green and is surrounded by the active-site pocket. A disordered region (residues 200–240 in Fig 1. B) showed the highest uptake, followed by the active-site loops.

**Figure 5.**
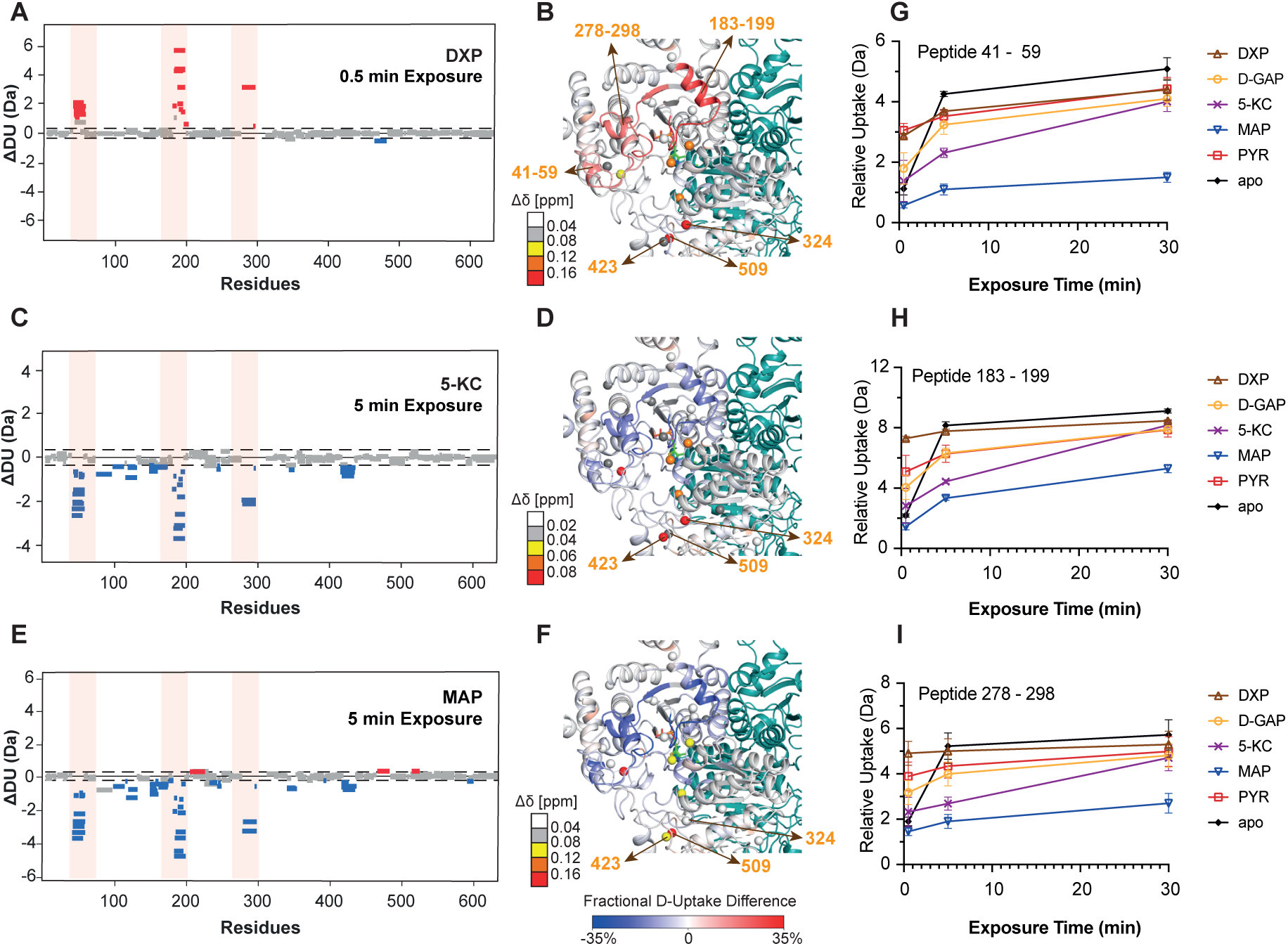
HDX differential analysis of ligand binding. Differential uptake values were calculated as the deuterium uptake in the ligand-bound state minus that of the apo state. Hybrid statistical significance was assessed using Deuteros 2.0 (p < 0.02). Differential HDX uptake was mapped onto one subunit of the DXS structure, and NMR chemical shift perturbations were mapped onto the δ_1_-methyl groups of isoleucine residues in the same subunit. The other subunit was coloured in cyan. (**A-B**) 1 mM DXP binding induced substantial increases in deuterium uptake within active-site loops (residues 41–59, 183–199, and 278–298), consistent with adoption of an open conformation that facilitates product release. (**C-D**) 40 µM MAP binding caused pronounced decreases in uptake within these same active-site regions, as well as in residues 416–437 containing R420, indicating stabilization of a closed conformation. (**E-F**) 800 µM 5-KC produced a protection pattern similar to MAP and induced CSPs near the active site, demonstrating that it binds within the active-site region and traps the enzyme in a closed conformation. **(G-I)** Relative deuterium incorporation curves for peptides 41–59, 183–199, and 278–298 in the HDX-MS experiment. Data are presented as mean values ± SD, where error bars represent the standard deviation. Each measurement is based on three technical replicates (n = 3). Binding of either 5-KC or MAP markedly reduces deuterium uptake relative to the apo state. However, the protective effect conferred by 5-KC is attenuated compared to that of MAP at extended exchange time points.

### Mixed EX1/EX2 Exchange Kinetics Reveal Conformational Changes

As previously noted, the most pronounced HDX changes across all ligands occurred in peptides 41–59, 183–199, and 278–298 (Fig. 5). These regions exhibited a bimodal distribution in the HDX-MS experiment (Fig. 6A), consistent with previous findings for the apo state and with the ligands D-GAP, DXP, and MAP (38). The isotopic distributions were deconvolved using pyHXExpress and the results revealed a mixture of EX2 and EX1 kinetics. Specifically, the centroid of the first cluster (blue) shifted progressively with increasing deuterium exposure time (EX2-type behaviour), whereas the centroid of the second cluster (red) remained constant while increasing in relative intensity (EX1). Under pure EX1 kinetics, which is quite rare, hydrogen exchange occurs via global unfolding events where the rate of closing (k_close_) is significantly slower than the exchange rate (k_ex_). Conversely, under EX2 kinetics, exchange proceeds through local fluctuations where k_close_ is much faster than k_ex_. Here, EX2 behaviour is observed for all other peptides, and also initially for the three regions highlighted above (Fig. 6A, Fig. S26, and S27). The mixed EX1/EX2 behaviour indicates the presence of two distinct populations within these regions: one exhibiting EX2 kinetics and the other exhibiting EX1 kinetics, with the EX1 population increasing at the expense of the EX2 population over time. Early time points in HDX-MS are usually considered to correlate with fast dynamics, whereas later time points highlight protection differences between states which require longer sampling to appear in the spectra. It should be emphasized that these two populations do not correspond to ligand-bound and unbound states; rather, they represent two intrinsic conformations of the apo-enzyme. The presence of two populations within a mixed EX1/EX2 regime signifies that the amide groups incorporate deuterium both via local fluctuations in the closed state (contributing to the first cluster, EX2; shown in blue in Fig. 6A) and through cooperative unfolding events (contributing to the second cluster, EX1; shown in red in Fig. 6A) (40). Consequently, the presence of these mixed EX1/EX2 isotopic envelopes (Fig. 6A and Fig. S26-27) demonstrates that these regions interconvert between discrete, locally fluctuating closed and open states, which likely correlate with enzymatic function and structural dynamics. It is particularly noteworthy that 5-KC and MAP show the least extent of EX1-type behaviour over the time course, suggesting that they are predominantly exchanging from a closed state. Analysis of the ligand-bound crystal structures of *D. radiodurans* DXS (18) suggested that MAP traps DXS in a closed, structured pre-decarboxylation state wherein the side chains of H49, I185, and H299 (which are within the three regions that show mixed EX1/EX2 behaviour) interact with the MAP-TPP adduct, stabilizing the corresponding loop. This contrasts with the open state marked by disordering of loops 183–199 and 278–298 (Fig. 6B–C) that was seen in the post-decarboxylation enamine intermediate form produced following incubation with pyruvate (18).

**Figure 6.**
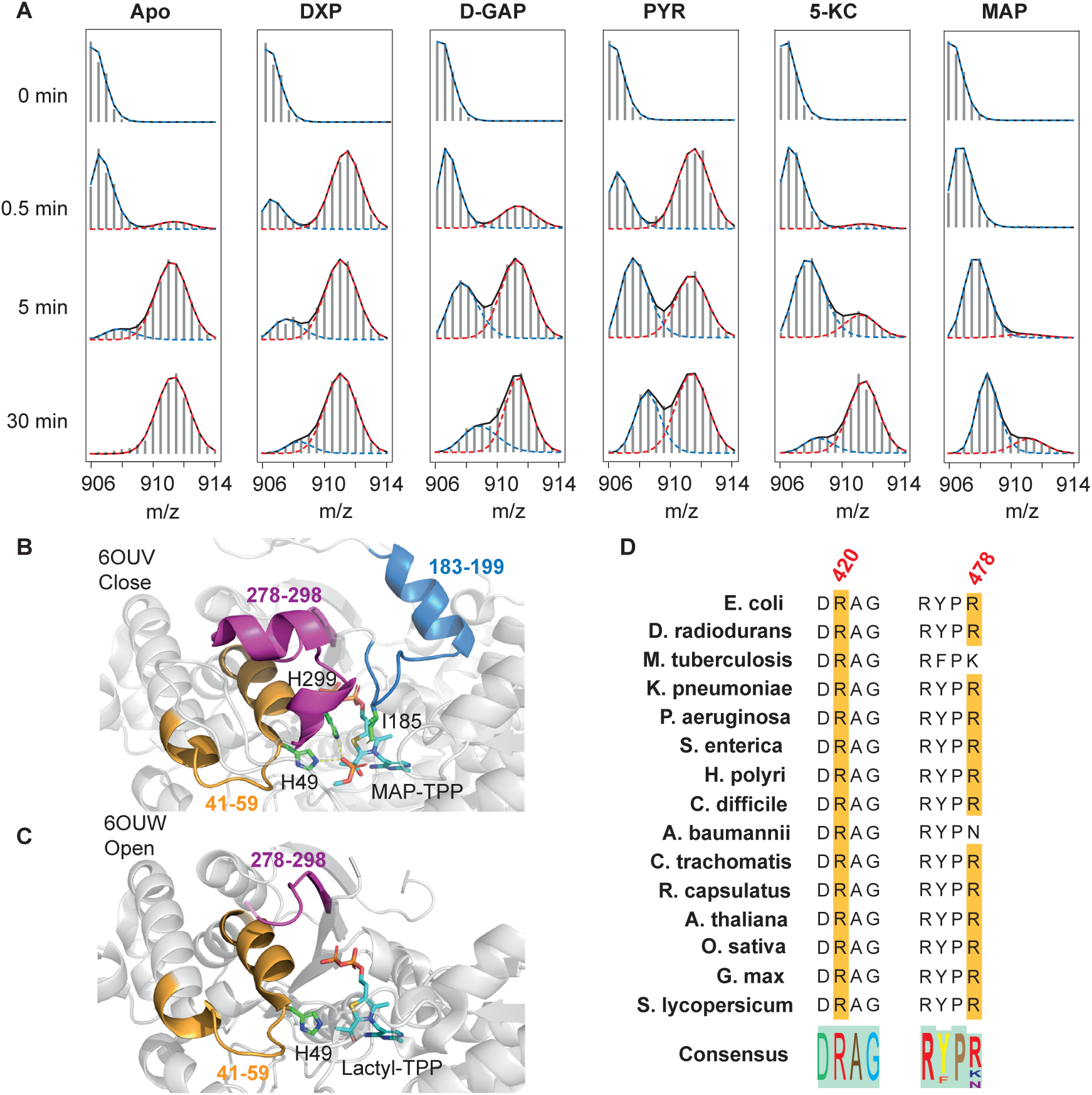
Bimodal distributions of active site loop 183–199 and evolutionary conservation analysis of R420 and R478. (**A**) Loop 183–199 exhibited mixed EX1/EX2 behaviour in the HDX-MS experiments (representative of three replicates), indicating the presence of both a structured closed conformation with local fluctuations and a disordered open conformation in solution. Similar behaviour was observed for peptide 41-59 (Fig. S26) and 278-298 (Fig. S27), whereas all other peptides exhibited EX2 kinetics. Deconvolution of mass spectra was performed using pyHXExpress. DXP increased the population of the second isotopic cluster, corresponding to higher deuterium uptake, consistent with stabilization of an open state that promotes product release. In contrast, the inhibitors MAP and 5-KC reduced accumulation of the second cluster, indicating that both compounds trap the enzyme in a closed conformation. Substrates pyruvate and D-GAP induced an open conformation at early time points (30 s), but a closed conformation at later time points (5 min and 30 min), reflecting the combined effects of conformational cycling and ligand binding during catalysis. (**B-C**) MAP-bound (PDB: 6OUV) and post-decarboxylation (PDB: 6OUW) structures of *D. radiodurans* DXS (18) revealed the ordered to disorder arrangement of loops 183-199 (blue) and 278-298 (purple) which corresponds to the mixed EX1/EX2 behaviour observed in the HDX experiment. (**D**) Multiple sequence alignment reveals that arginine residues R420 and R478 are highly conserved across species, underscoring their essential role in 5-KC recognition and explaining the broad-spectrum herbicidal efficacy of clomazone.

## Discussion

Plants and microorganisms metabolize clomazone via cytochrome P450 enzymes, and its herbicidal activity largely depends on whether the organism can generate and stabilize more phytotoxic derivatives, such as the keto and hydroxamate forms. The hydroxamate derivative was originally identified as an intermediate during the plant biotransformation of clomazone, and its accumulation has been associated with plant susceptibility (41). Our proton NMR spectra of 5-KC demonstrated that it exists in equilibrium between its keto and hydroxamate forms at neutral pH and undergoes spontaneous hydrolysis to the ring-opened hydroxamate form under mildly alkaline conditions. The target enzyme, DXS, is localized in the plant chloroplast stroma or bacterial cytosol, environments characterized by neutral to alkaline pH. Under these physiological conditions, both the 5-keto and hydroxamate tautomers are likely present *in vivo*; therefore, determining which form of 5-KC predominates within the experimental system is essential for elucidating its mechanism of action and designing new inhibitors. In our NMR and HDX-MS experiments, the hydroxamate form was predominant.

Previous kinetic studies classified 5-KC as an uncompetitive inhibitor with respect to pyruvate and a mixed or non-competitive inhibitor with respect to D-GAP, suggestive of binding outside the canonical active site (12). However, the NMR spectra of DXS in complex with 5-KC displayed a CSP pattern closely resembling that induced by DXP, and its HDX-MS protection profile paralleled that of MAP, particularly in peptide 416-437, strongly indicating that 5-KC binds to free enzyme within or adjacent to the active site. The similar perturbation observed at residue I324 prompted further molecular docking and mutagenesis studies. The spectra of the R420A and R478A variants exhibited pronounced perturbation at I324, confirming our hypothesis that interactions with these two arginine residues mediate the spectral perturbation of I324. Moreover, 5-KC failed to bind either R420A or R478A, demonstrating that both arginine residues are essential for its recognition. The spectra of both mutants showed minimal CSPs at active-site residues (e.g. I98, I409, and I423) relative to wild-type DXS (Fig. 3A and Fig. S11), indicating that the hydrophobic core remained structurally intact and ruling out the possibility that the loss of 5-KC binding in R420A and R478A was caused by local structural collapse or severe distortion of the active site. Furthermore, 5-KC exhibited mild protection from H-D exchange, similar to MAP, in peptide 416–437 (Fig. S18 and S21), which may be due to the formation of salt bridge interaction(s) with R420. Therefore, our data demonstrated that R420 and R478 directly contributed to the energetic network of 5-KC binding. Sequence alignments suggest these arginine residues are highly conserved across the DXS family, particularly for R420, which lies within the DXS-specific DRAG motif, providing a mechanistic explanation for the broad inhibitory activity of 5-KC across diverse DXS orthologues (Fig. 6D).

Titrating 5-KC into DXS in the presence of D-GAP and pyruvate caused multiple peak splitting in our NMR experiments, especially for I324, which made it impossible to determine the Kd in the presence of substrate. However, competitive NMR binding assays of 5-KC and product DXP suggested that they were partially competitive. These findings appear to conflict with previous inhibition kinetic studies of 5-KC (12, 35), a discrepancy likely attributable to the complexity of the catalytic mechanism. Unlike other ThDP-dependent enzymes that follow a classic ping-pong mechanism, recent studies have demonstrated that DXS operates via a rapid-equilibrium random sequential mechanism that shifts to an ordered mechanism at high pyruvate concentrations. Consequently, steady-state inhibition kinetics alone cannot definitively identify the ligand-binding site.

The mixed EX1/EX2 behaviour revealed in HDX-MS experiments suggested there is a conformational equilibrium between closed and open states of DXS, in agreement with the NMR results. Pyruvate and D-GAP bind DXS with relatively low affinity (Kₘ values of 88.6 µM and 175.5 µM, respectively). Both ligands exhibited slow-exchange behaviour in the methyl-TROSY NMR spectra, indicating the presence of an energetic barrier that is likely associated with conformational changes occurring during the binding process. The large displacement of the NMR resonance of I185 (Fig. 1C-D) confirms that significant conformational adjustments accompany substrate engagement, consistent with HDX-MS data for loop 183–199. As noted above, ligand engagement significantly shifts the closed–open conformational equilibrium in a manner consistent with each ligand’s biochemical role. The pronounced destabilizing effect of DXP aligns with its function as the reaction product, as loop opening is necessary to release DXP from the active site and reset the enzyme for the next catalytic cycle. In contrast, MAP and 5-KC stabilized DXS in a closed conformation which is consistent with their inhibitory mechanism: preventing the conformational transitions required for turnover by locking the enzyme in a catalytically incompetent closed state. However, the protection effect of 5-KC is weaker compared to that of MAP, likely reflecting differences in their binding modes. MAP acts as a dual-substrate mimic which forms a dead-end complex with DXS via a covalent linkage to the TPP cofactor, thereby locking the protein in a predominantly closed conformation, and can also inhibit other TPP-dependent enzymes, such as pyruvate dehydrogenase E1 subunit (PDC E1) (42). By contrast, 5-KC selectively inhibits DXS by interacting non-covalently with highly conserved residues (one of them within the recognition motif), accounting for its comparatively modest protective effect in HDX experiments.

The distinct dual structural response observed in the HDX-MS experiments in three active-site peptides upon ligand engagement is of much interest and warrants further mechanistic interpretation. It likely arises from heterogeneous dynamics across different segments of a given peptide, wherein amide protons directly involved in ligand binding or stabilized within structured regions are showing slower exchange, while adjacent residues exhibit increased conformational flexibility and accelerated solvent exchange. This interpretation is supported by deuterium uptake curves for four shorter peptides (regions 42-50, 44-50, 51-58, and 51-59) spanning region 41–59 (Fig. S28). Upon DXP binding, consistent deprotection was observed in peptides 43–50 and 44–50, contrasting with the protection detected in peptides 51–58 and 51–59. Together, these profiles indicate that the early ligand-induced increase in deuterium uptake arises primarily from the loop-containing segment (residues 43–50), whereas subsequent protection originates from the helical motif spanning residues 51–59. A contrasting case is provided by residue I280 within the β-sheet of the conformationally dynamic region 278–299 identified by HDX-MS, which displays minimal NMR CSPs upon ligand binding (Fig.S23-25) indicating that its local environment is largely unperturbed.

A possibility that cannot be ruled out on the basis of our current data is that the bimodal structural response we observe here may arise from induced active-site asymmetry within the dimer. Canonical TPP-dependent enzymes feature coupled active sites that operate via half-of-the-sites reactivity (43, 44), whereby only one monomer active site engages substrate at a time. Although DXS does not adhere strictly to a classical ping-pong mechanism, turnover still necessitates CO_2_ release prior to reaction with the second substrate. As noted above (Fig. 6B–C), pre- and post-decarboxylation intermediates require distinct conformations, and conformational heterogeneity already exists in the apo enzyme. Thus, this structural dichotomy reflects a synergistic interplay between ligand binding and conformation change (45): substrate binding accelerates transitions between the open and closed states, producing early deprotection, whereas subsequent protection relative to the apo state reflects direct ligand stabilization.

In this work, we investigated the structural basis of 5-KC’s inhibition of DXS, an agriculturally important, homodimeric TPP-dependent enzyme whose unusually large and dynamic active site has hampered structural characterization by X-ray crystallography or cryo-EM due to intrinsic loop mobility and the low affinity of substrates and inhibitors. To overcome these limitations, we established a methyl-TROSY HMQC NMR approach that enables sensitive detection of ligand-induced perturbations across the enzyme, and we complemented this with HDX-MS to quantify how different ligands reshape the conformational landscape of DXS. Using this integrated strategy, we demonstrated that 5-KC, the bioactive metabolite of the important herbicide clomazone, first converts into its open hydroxamate form, engages a pair of highly conserved arginine residues, and stabilizes DXS in a low-dynamic conformational state. Furthermore, the HDX-MS experiments revealed a distinctive, dual structural response, encompassing both direct ligand engagement and localized conformational rearrangement within a single peptide. These findings elucidate the molecular basis of 5-KC selectivity and broad-spectrum efficacy against DXS, establishing a structural and dynamic framework to guide the rational design of next-generation DXS inhibitors for herbicide or antimicrobial discovery.

## Acknowledgement

We acknowledge support from the UKRI BBSRC White Rose DTP (grant BB/S200026/1) and Syngenta. Funding for the Waters M-Class UPLC, HDX Manager, LEAP Sample Handling Robot, and Waters Synapt G2-Si was provided by the BBSRC (BB/M012573/1). We thank Dr Arnout Kalverda (Astbury BioStructure Laboratory NMR Facility) for expert technical support.

## Competing Interests

NM and CGN are employees of Syngenta UK Ltd. Other authors declare no competing interests.

