## Supplementary data for "The bioactive form of the herbicide clomazone stabilises a closed yet dynamic architecture in its target enzyme 1-deoxy-D-xylulose 5-phosphate synthase"

### Content



Figure S1. Purification of isotope-labelled and unlabelled *E. coli* DXS wild-type (WT) and variants R420A and R478A. ... 4

Figure S2. Comparison of NMR spectra of *E. coli* DXS I185V/I368V and WT. ... 5

Figure S3. Pyruvate binding spectra of mutants I185V and I368V. ... 6

Figure S4. MAP binding spectra of mutants I185V and I368V. ... 7

Figure S5. 5-KC titration spectra into 50 µM *E. coli* DXS WT (left) with expanded view (right). ... 8

Figure S6. $^{1}H$ NMR (950 MHz) spectra of 1mg/mL 5-KC in $DMSO\text{-}d_6$. ... 9

Figure S7. $^{1}H$ NMR spectra (950 MHz) of 1mg/mL 5-KC in $D_2O$ or $Tris\text{-}d_{11}$ buffer (pH 8.0). ... 10

Figure S8. HRMS analysis 5-KC in $D_2O$ in the presence of KOH. ... 11

Figure S9. Sequence Alignment of *E. coli* DXS WT (top) and R420A variant (bottom). ... 12

Figure S10. Sequence Alignment of *E. coli* DXS WT (top) and R478A (bottom). ... 13

Figure S11. Spectra comparison of mutant R478A and WT (left) and 5-KC binding to R478A (right). ... 14

Figure S12. $^{13}C$-pyruvate binding spectra to DXS WT. ... 15

Figure S13. Pyruvate binding spectra to 50 µM R420A. ... 16

Figure S14. Pyruvate binding spectra to 50 µM R478A. ... 17

Figure S15. D-GAP binding spectra to 50 µM R420A and R478A variants. ... 18

Figure S16. DXP binding spectra to 50 µM R420A and R478A variants. ... 19

Figure S17. Sequence coverage map of *E. coli* DXS WT in HDX-MS experiments. ... 21

Figure S18. Woods plot of 5-KC at three time points in HDX-MS experiments. ... 22

Figure S19. Woods plot of DXP at three time points in HDX-MS experiments. ... 23

Figure S20. Woods plot of D-GAP at three time points in HDX-MS experiments. ... 24

Figure S21. Woods plot of MAP at three time points in HDX-MS experiments. ... 26

Figure S22. Woods plot of pyruvate at three time points in HDX-MS experiments. ... 27

Figure S23. NMR CSP and differential HDX data for DXP, MAP, and 5-KC mapped on *E. coli* DXS structure. ... 28

Figure S24. NMR CSP and differential HDX data for D-GAP and pyruvate mapped on *E. coli* DXS structure. ... 29

Figure S25. NMR probes proximal to three EX1/EX2 exchange regions resolved by HDX-MS. ... 30

Figure S26. Bimodal deuterium uptake distributions of active site loop 41-59. ... 31

Figure S27. Bimodal deuterium uptake distributions of active site loop 278-298. ... 32

### Abbreviations

| | |
| --- | --- |
| 5-KC | 5-Ketoclomazone |
| DXS | 1-Deoxy-D-xylulose-5-phosphate synthase |
| MEP | Methylerythritol-phosphate |
| TROSY | Transverse Relaxation-Optimized Spectroscopy |
| NMR | Nuclear Magnetic Resonance |
| HDX-MS | Hydrogen/Deuterium Exchange Mass Spectrometry |
| HRMS | High-Resolution Mass Spectrometry |
| DX | 1-Deoxy-D-xylulose |
| TPP | Thiamine diphosphate / Thiamine pyrophosphate |
| DXP | 1-Deoxy-D-xylulose-5-phosphate |
| IPP | Isopentenyl diphosphate |
| DMAPP | Dimethylallyl diphosphate |
| Pyr | Pyruvate |
| D-GAP | D-glyceraldehyde 3-phosphate |
| TK | Transketolase |
| PDH | Pyruvate dehydrogenase |
| EM | Electron Microscopy |
| CSP | Chemical Shift Perturbation |
| HMQC | Heteronuclear Multiple Quantum Coherence |
| NOESY | Nuclear Overhauser Effect Spectroscopy |
| MAP | Methyl acetylphosphonate |

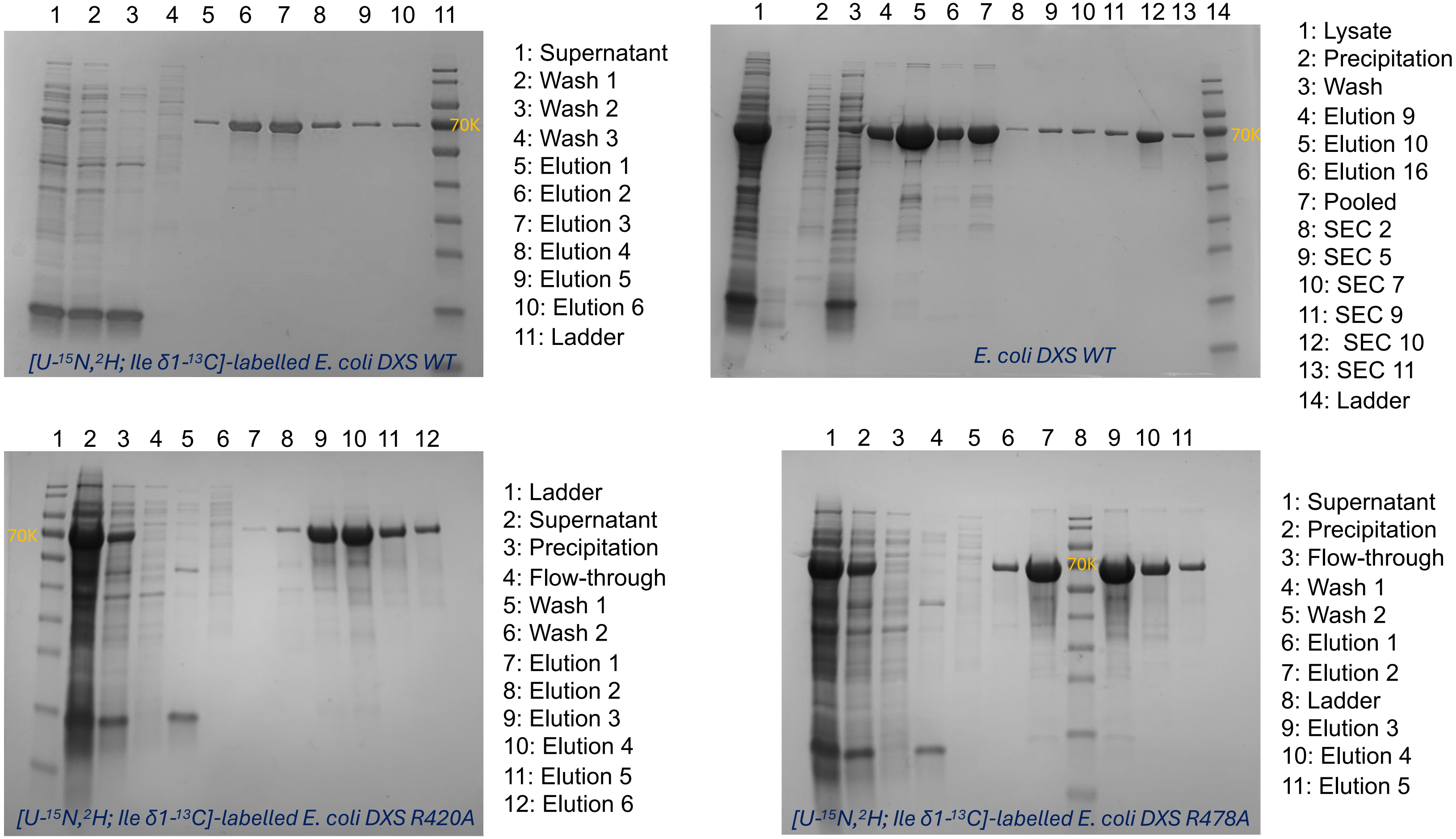


***Figure S1. Purification of isotope-labelled and unlabelled E. coli DXS wild-type (WT) and variants R420A and R478A.***

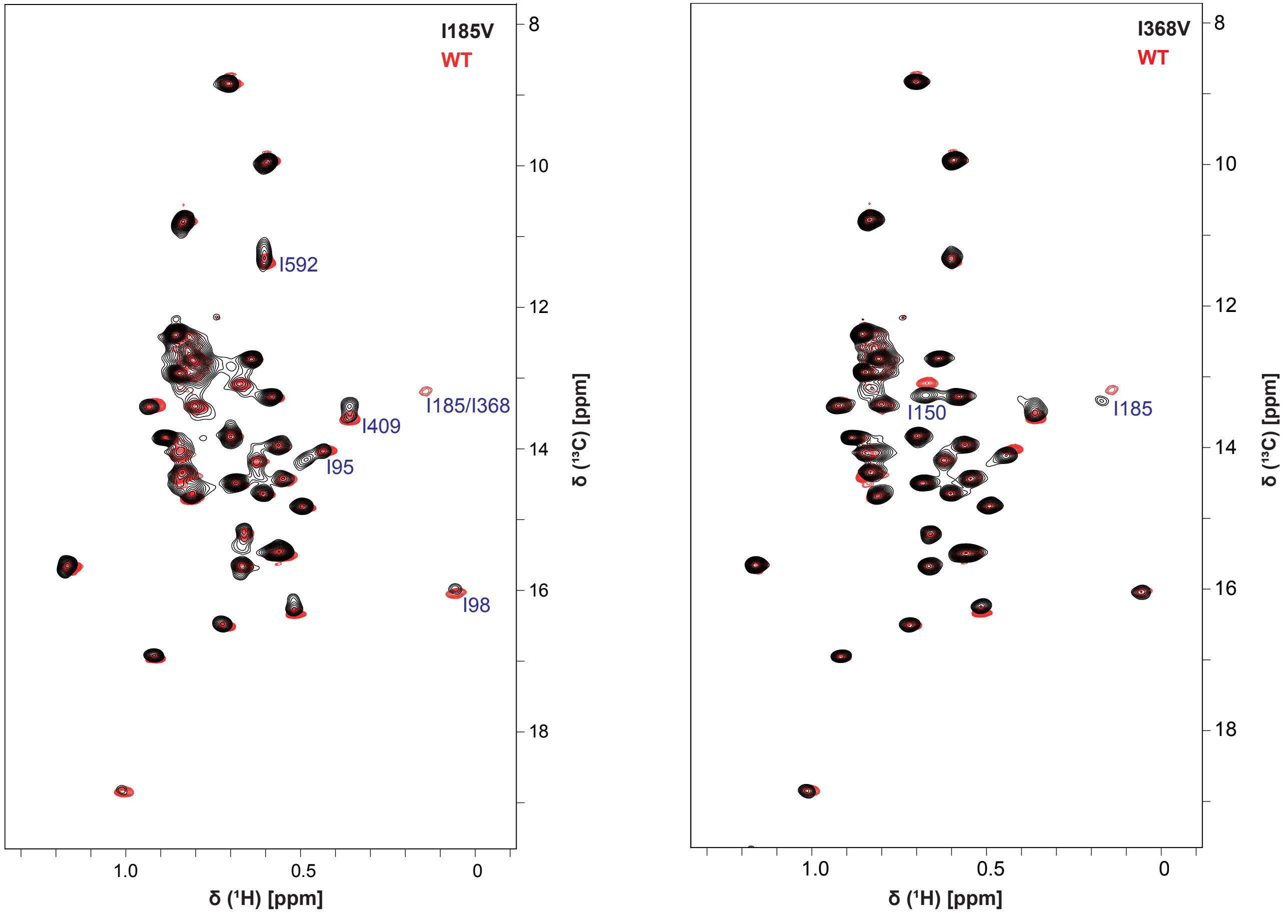


***Figure S2. Comparison of NMR spectra of E. coli DXS I185V/I368V and WT.***

MAP and pyruvate binding induced the appearance of additional resonances. To identify the originating residues, binding spectra for MAP and pyruvate were acquired using the I185V and I368V variants. Spectra were acquired using 100 µM protein. Unless otherwise stated, all NMR spectra of wild type and mutant DXS refer to Ile- $\delta_1$ $^{1}H$-$^{13}C$ SOFAST-HMQC spectra recorded on a 950M Hz spectrometer.

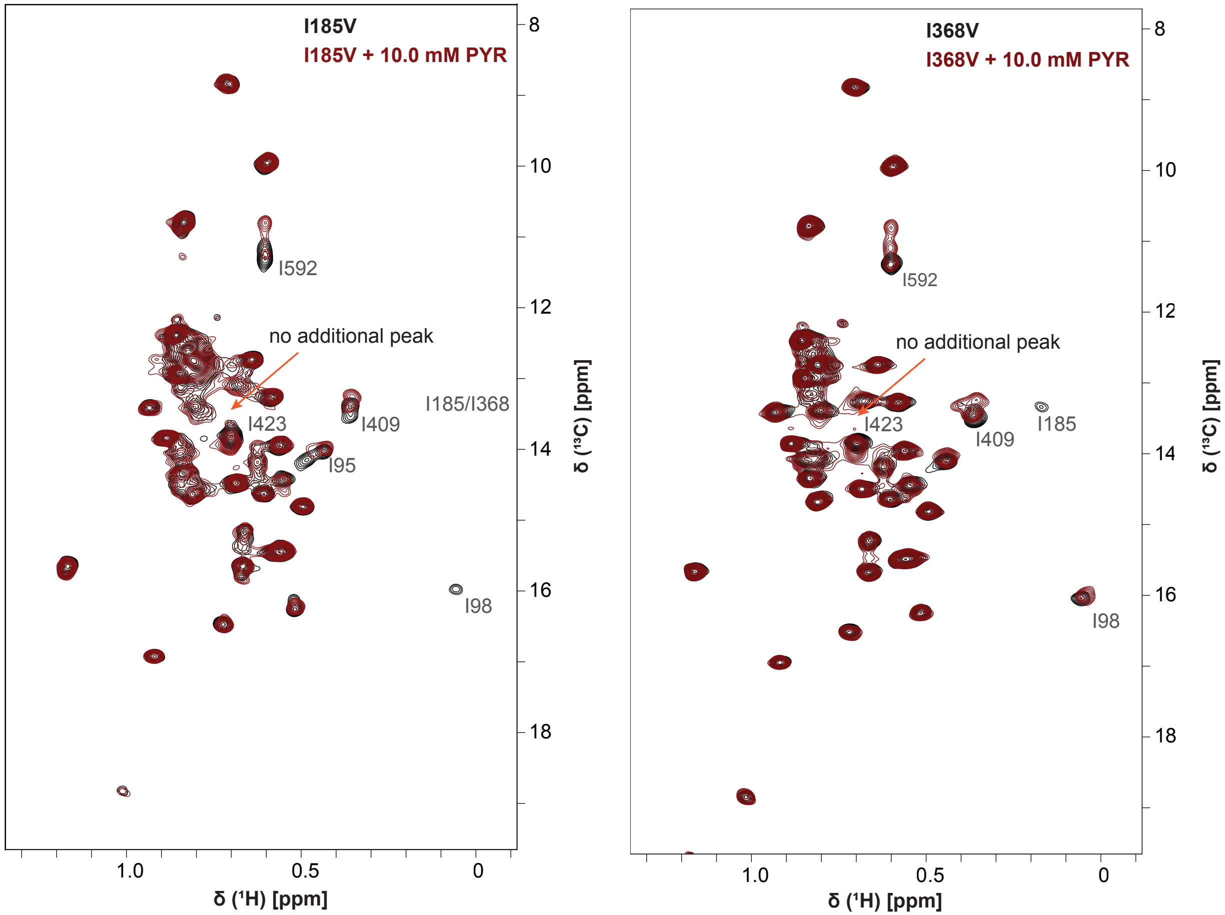


***Figure S3. Pyruvate binding spectra of mutants I185V and I368V.***

Pyruvate binding to *E. coli* DXS WT induced an additional NMR peak at $\delta_C$ 13.5 ppm and $\delta_H$ 0.72 ppm (see in Fig.1C), which is absent in the binding spectra of both variants. Therefore, this peak was ambiguously assigned to either I185 or I368. Because these active-site residues are both near the TPP cofactor, this ambiguity does not compromise data interpretation. Spectra were acquired using 100 µM protein.

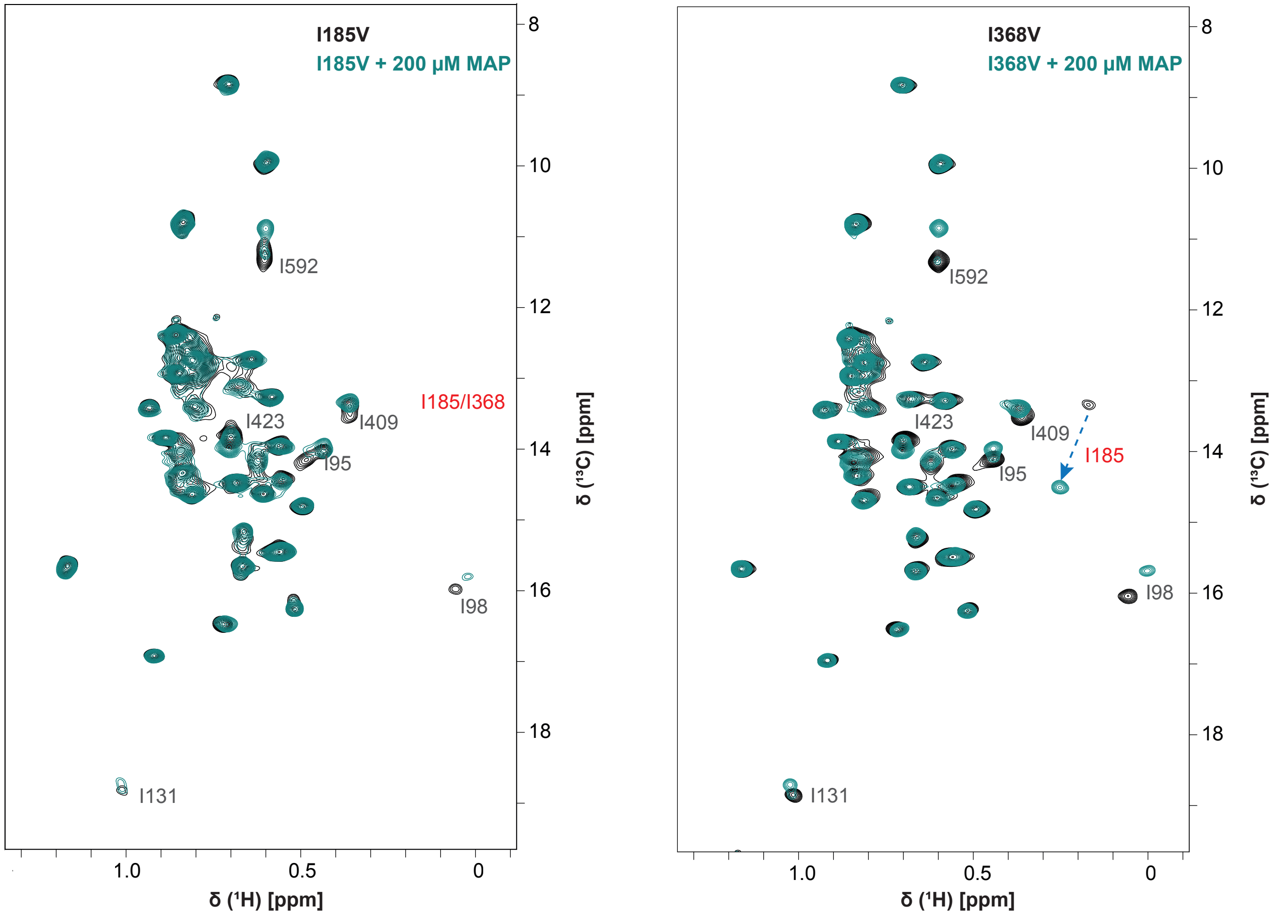


***Figure S4. MAP binding spectra of mutants I185V and I368V.***

MAP binding to *E. coli* DXS WT induced an additional NMR peak at $\delta_C$ 14.4 ppm and $\delta_H$ 0.27 ppm (see in Fig. 1E), which is absent in the I185V spectrum but retained in the I368V spectrum. Therefore, the observed perturbation is attributable to I185. Spectra were acquired using 100 µM protein.

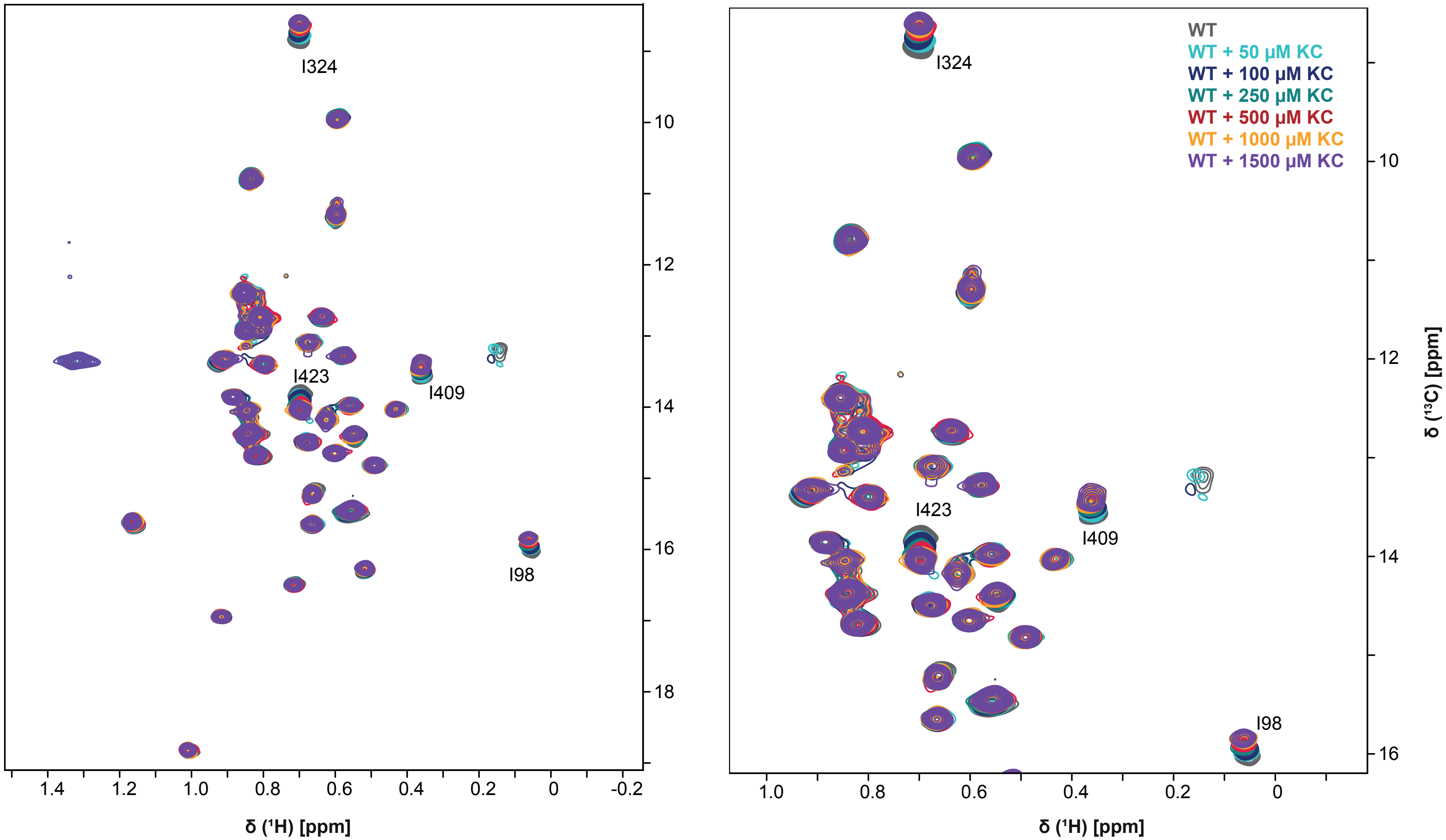



***Figure S5. 5-KC titration spectra into 50 µM E. coli DXS WT (left) with expanded view (right).***

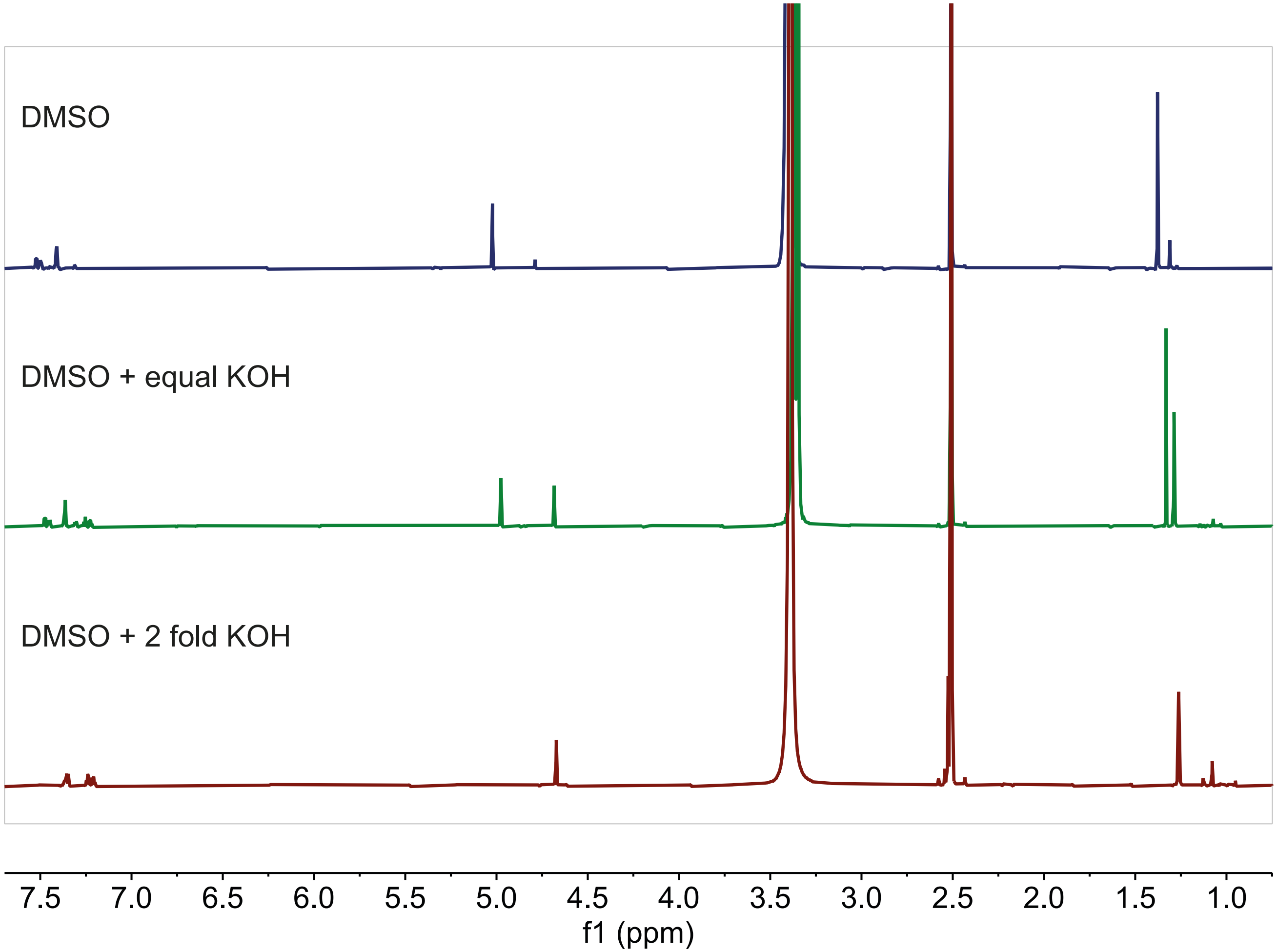


***Figure S6. $^1H$ NMR (950 MHz) spectra of 1mg/mL 5-KC in DMSO-$d_6$.***

Top: 5-KC alone; Middle: 5-KC with equimolar KOH; Bottom: 5-KC with two-fold equivalents of KOH.

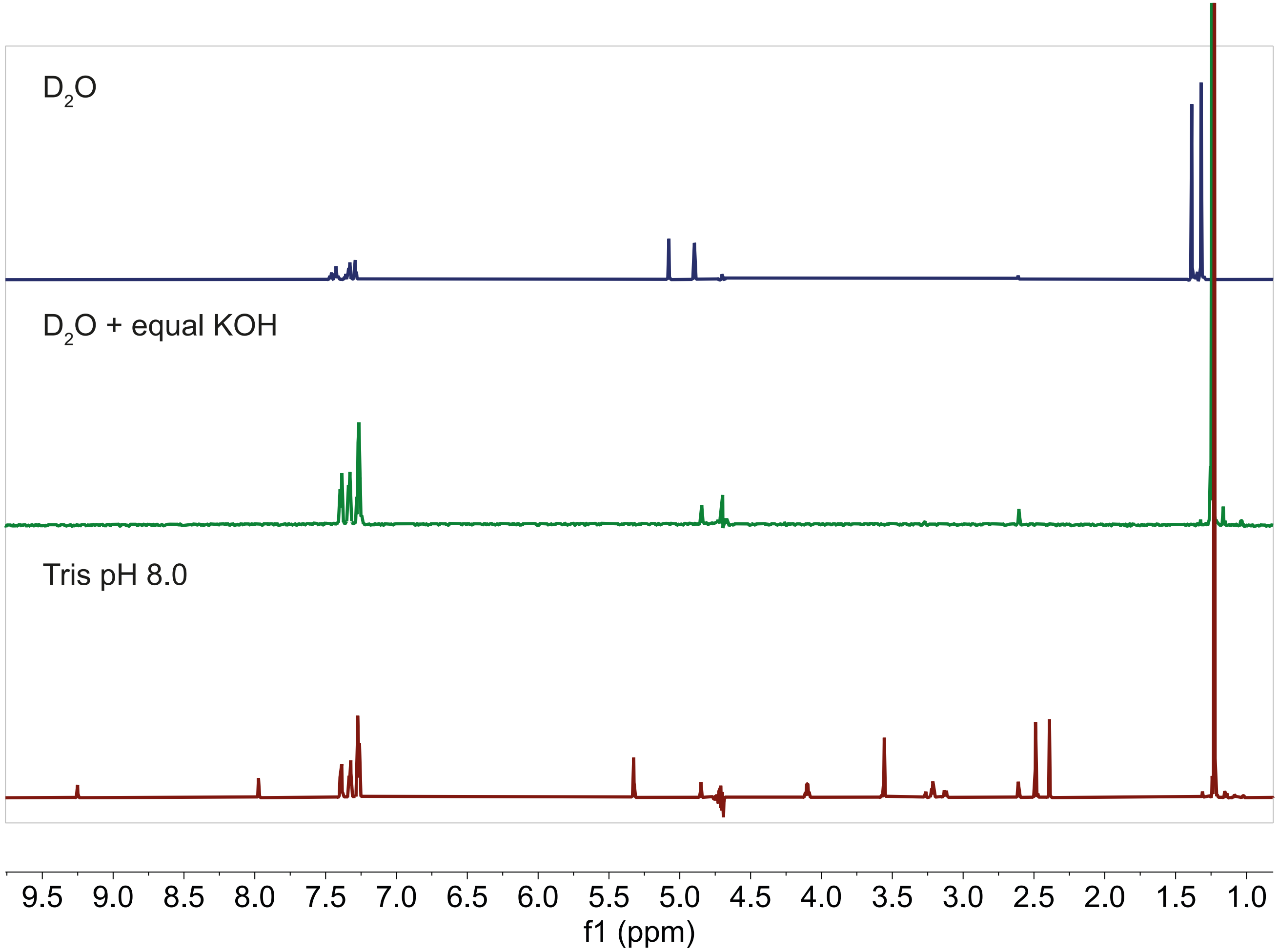


**Figure S7. $^1H$ NMR spectra (950 MHz) of 1mg/mL 5-KC in $D_2O$ or Tris-$d_{11}$ buffer (pH 8.0).**

Top: 5-KC alone in $D_2O$; Middle: 5-KC with equimolar of KOH in $D_2O$ (sample utilized for high resolution MS (HR-MS) analysis); Bottom: 5-KC in 50 mM Tris-$d_{11}$-HCl (pH 8.0) containing 100 mM NaCl, 2 mM $MgCl_2$, 0.5 mM TPP, and 5 mM DTT-$d_{10}$.

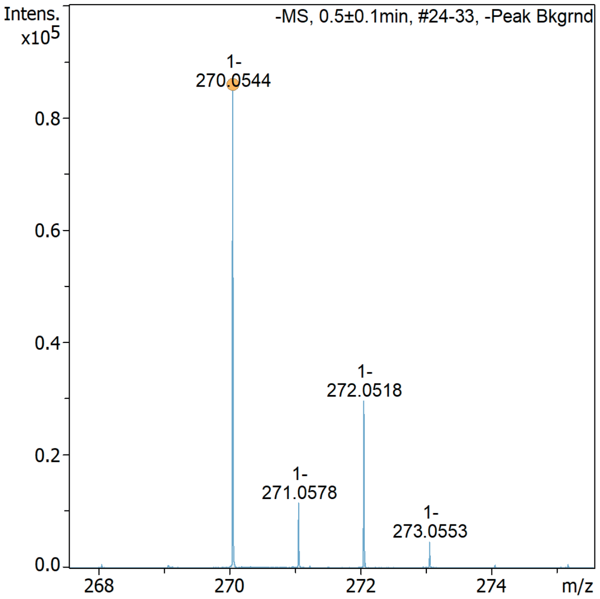


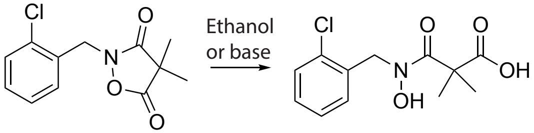


**5-Ketoclomazone**

$C_{12}H_{12}ClNO_3$

**Hydroxamate 1**

$C_{12}H_{14}ClNO_4$

| Meas. m/z | # | Ion Formula | m/z | err [ppm] | mSigma | Score | rdb | $e^-$ Conf | N-Rule | z | Adduct |
| --- | --- | --- | --- | --- | --- | --- | --- | --- | --- | --- | --- |
| 270.0544 | 1 | C12H13ClNO4 | 270.0539 | -1.9 | 8.4 | 100.00 | 9.0 | even | ok | 1- | M-H |

***Figure S8. HRMS analysis 5-KC in $D_2O$ in the presence of KOH.***

The detection of the $[M-H]^{-1}$ pseudomolecular ion indicates that ring-opening hydrolysis occurred under alkaline conditions.

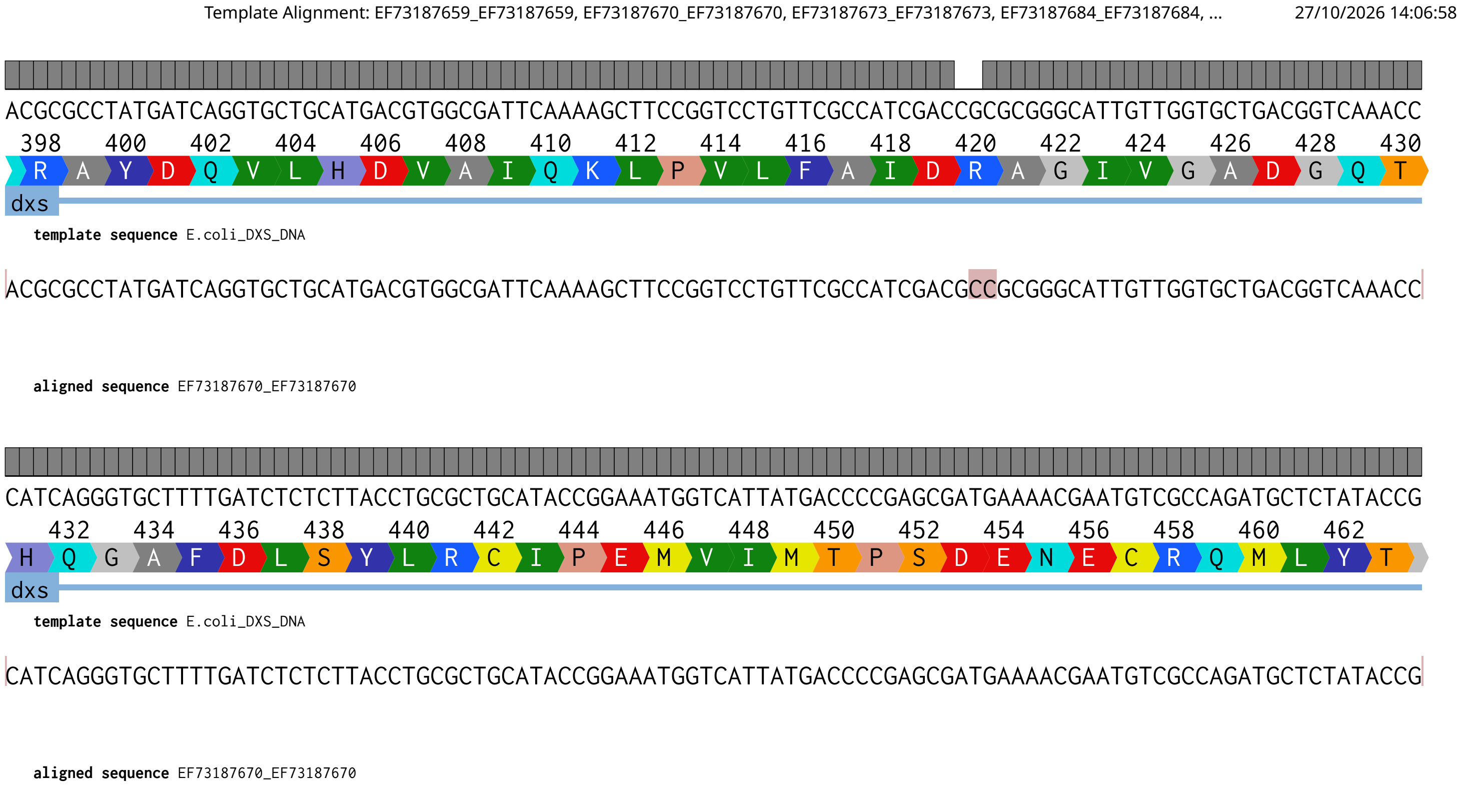


***Figure S9. Sequence Alignment of E. coli DXS WT (top) and R420A variant (bottom).***

Single-site mutagenesis of R420A was performed as described in the main text, and sequences were verified via Sanger sequencing.

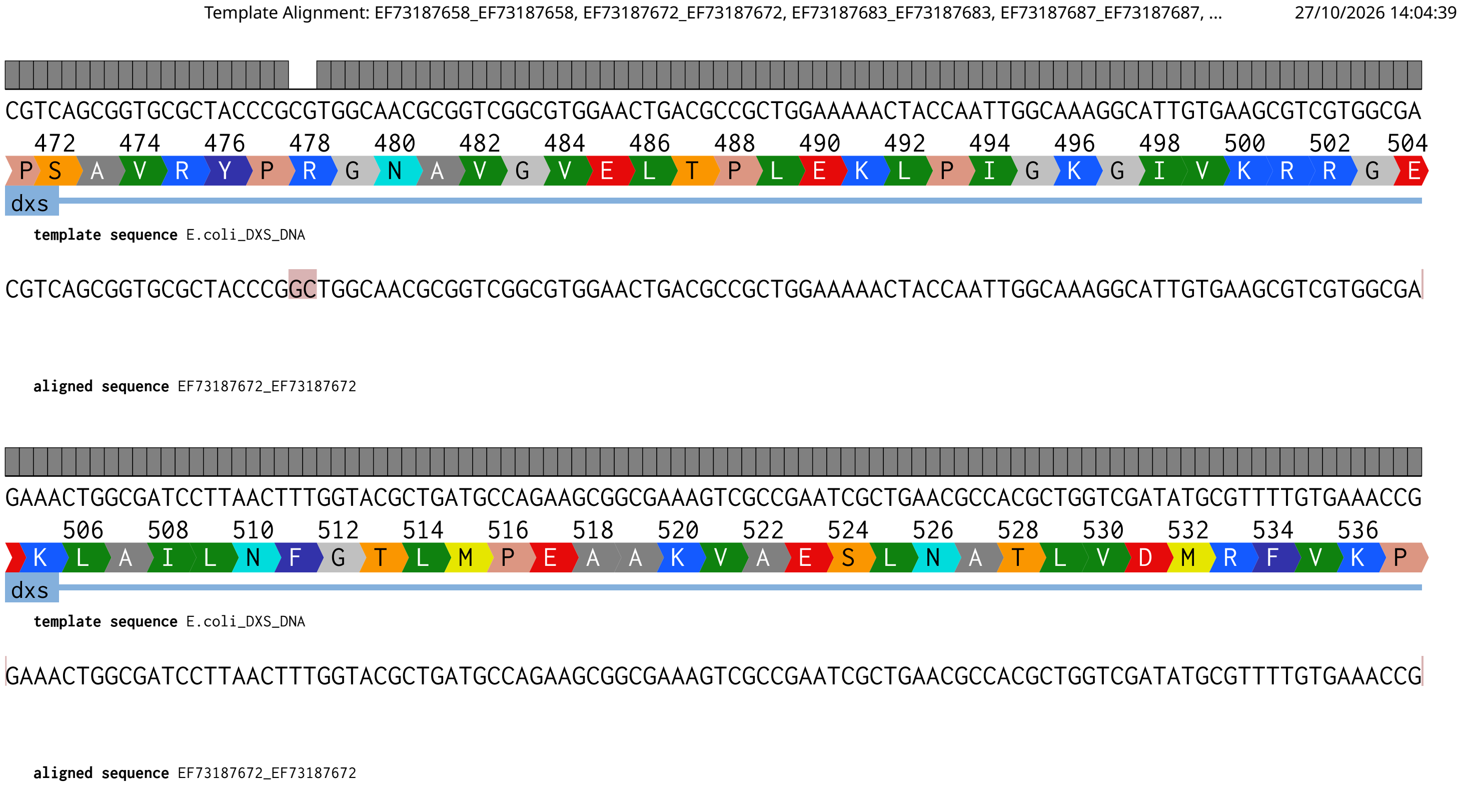


***Figure S10. Sequence Alignment of E. coli DXS WT (top) and R478A (bottom).***

Single-site mutagenesis of R478A was performed as described in the main text, and sequences were verified via Sanger sequencing.

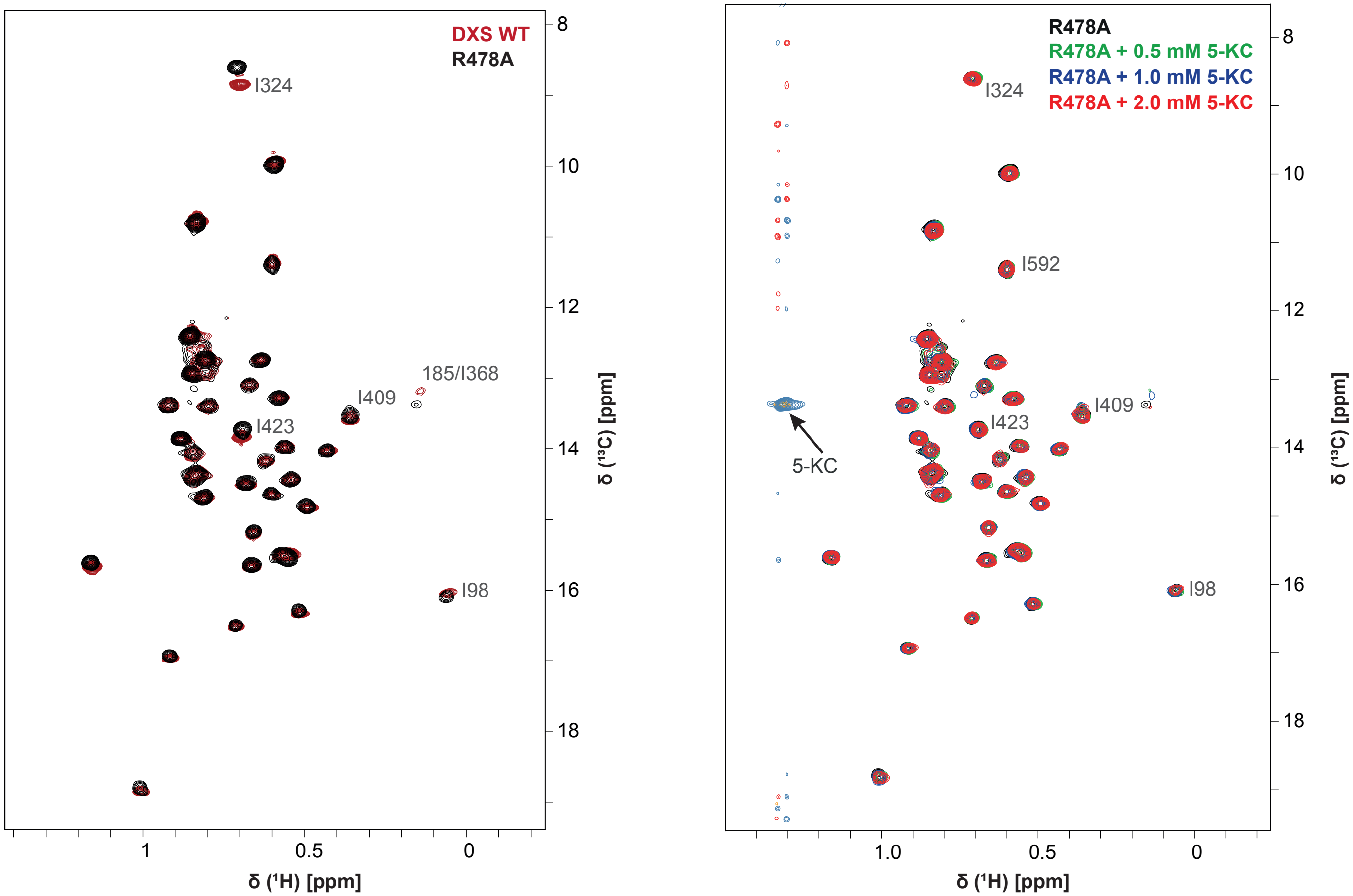


***Figure S11. Spectral comparison of mutant R478A and WT (left) and 5-KC binding to R478A (right).***

Left: Similar to the R420A variant, replacing arginine 478 with alanine induced a significant NMR CSP at residue I324. Minor perturbations at I98, I185/I368, I409, and I423 indicated that the R478A mutant preserves an intact homodimeric structure. Right: 5-KC failed to bind to 100 µM R478A. Indicated by an arrow is a residual signal from the unlabelled (natural abundance) 5-KC itself.

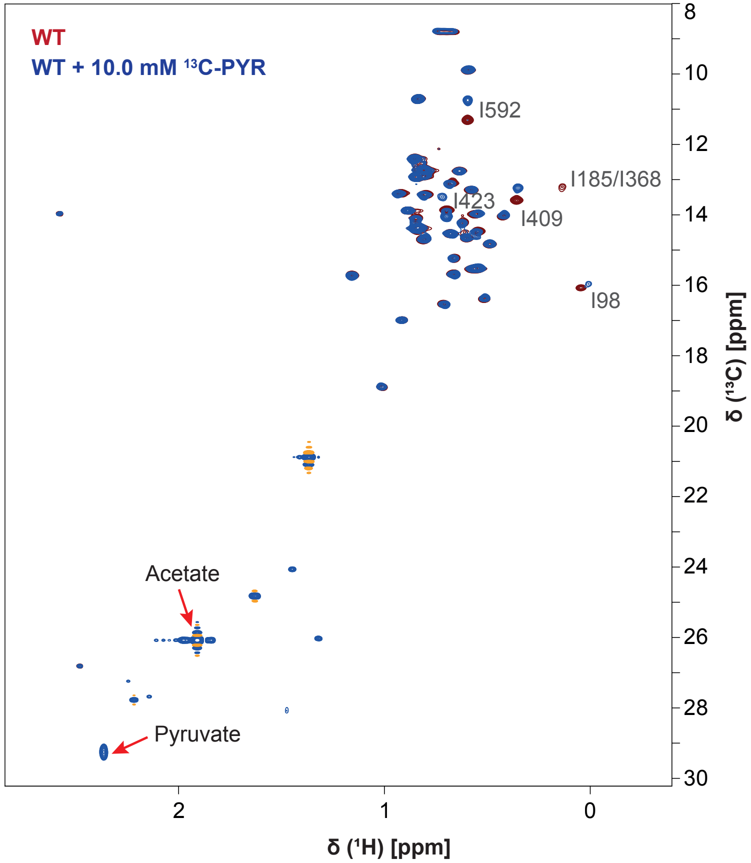


***Figure S12. $^{13}C$-pyruvate binding spectra to DXS WT.***

The spectra revealed pyruvate was converted to acetate ($\delta_H$ 1.91 ppm) by 100 μM DXS.

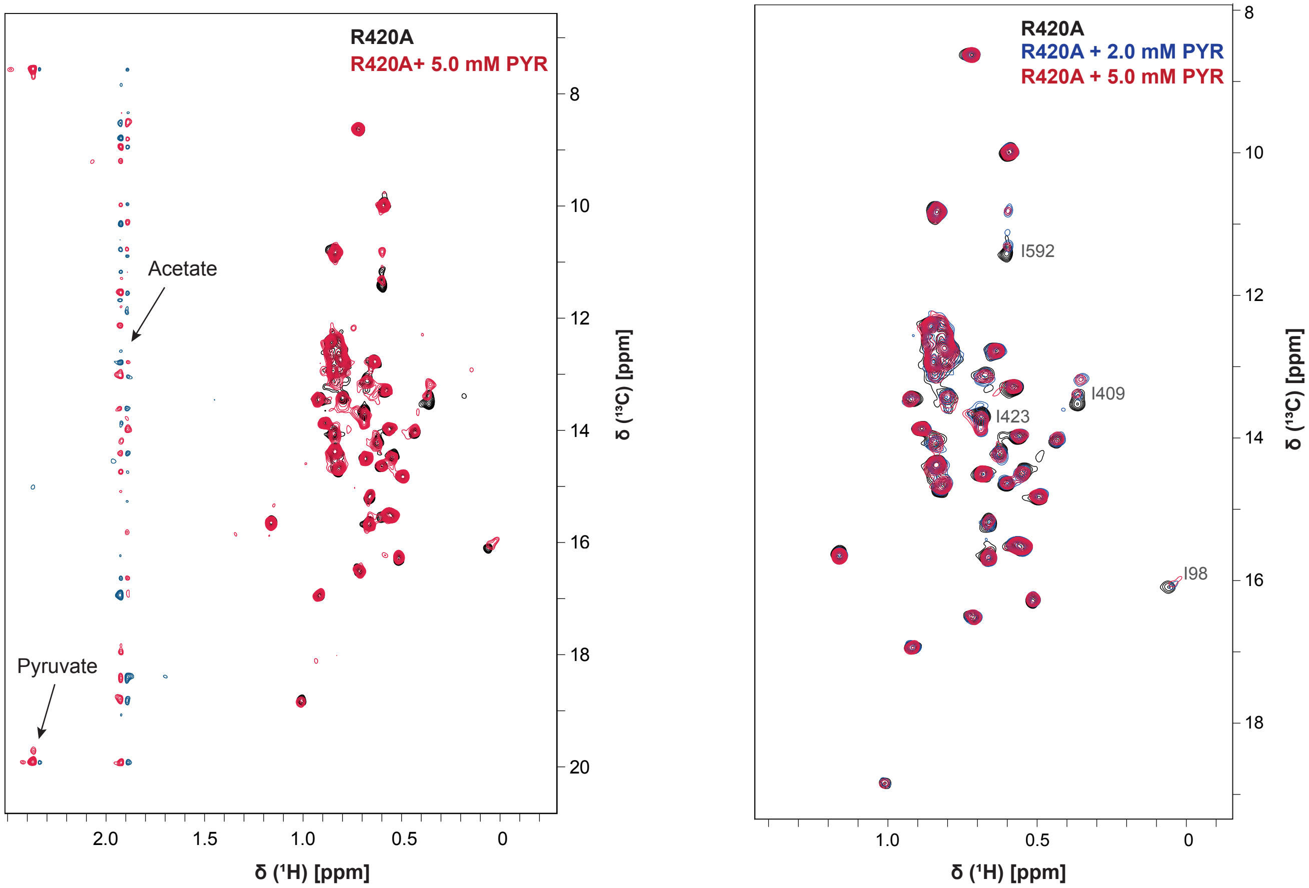



***Figure S13. Pyruvate binding spectra to 50 µM R420A.***

The $t_1$-noise stripe at 1.91 ppm suggested acetate accumulation, confirming that pyruvate binds to and is turned over by the R420A variant.

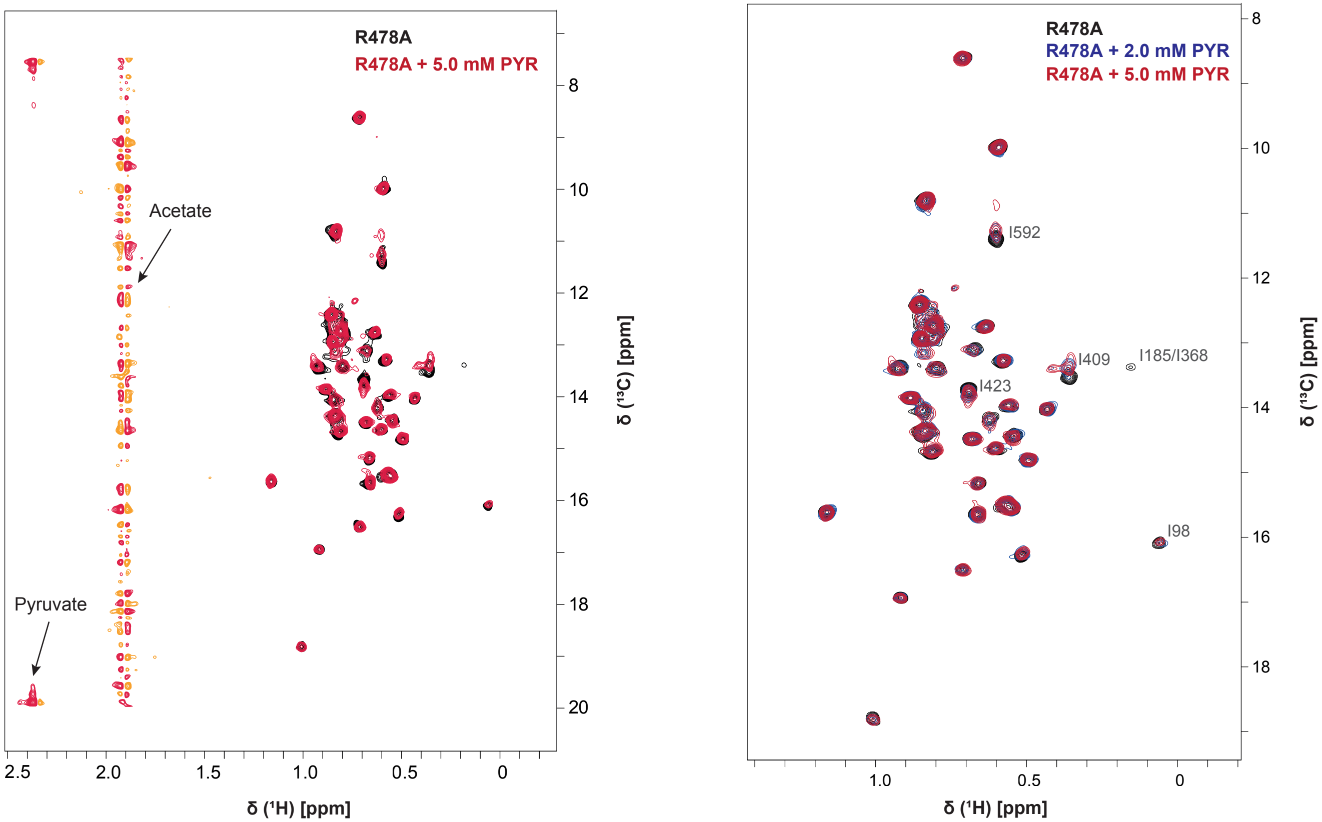


***Figure S14. Pyruvate binding spectra to 50 µM R478A.***

The $t_1$-noise stripe at 1.91 ppm suggested acetate accumulation, confirming that pyruvate binds to and is turned over by the R478A variant.

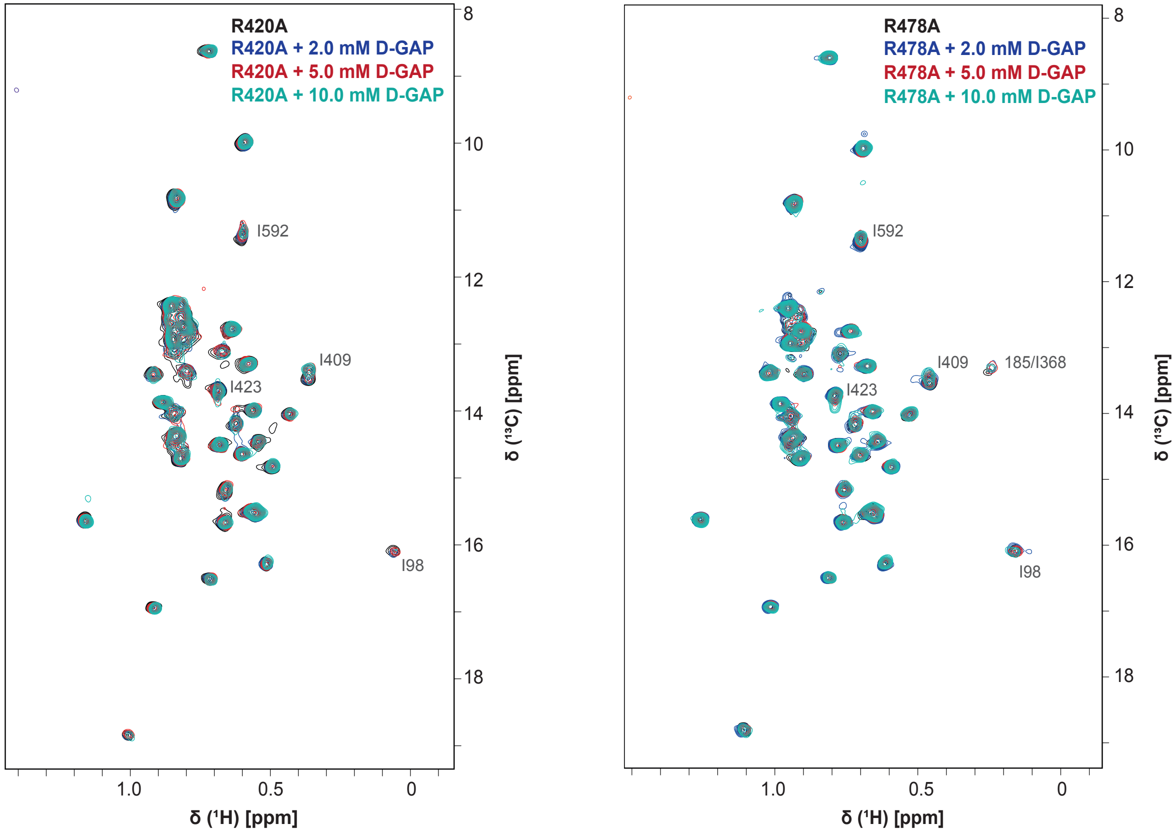


***Figure S15. D-GAP binding spectra to 50 µM R420A and R478A variants.***

Arginine-to-alanine substitution significantly alters D-GAP binding properties: only minimal perturbations are observed at residues I409 and I593 at a D-GAP concentration of 10 mM.

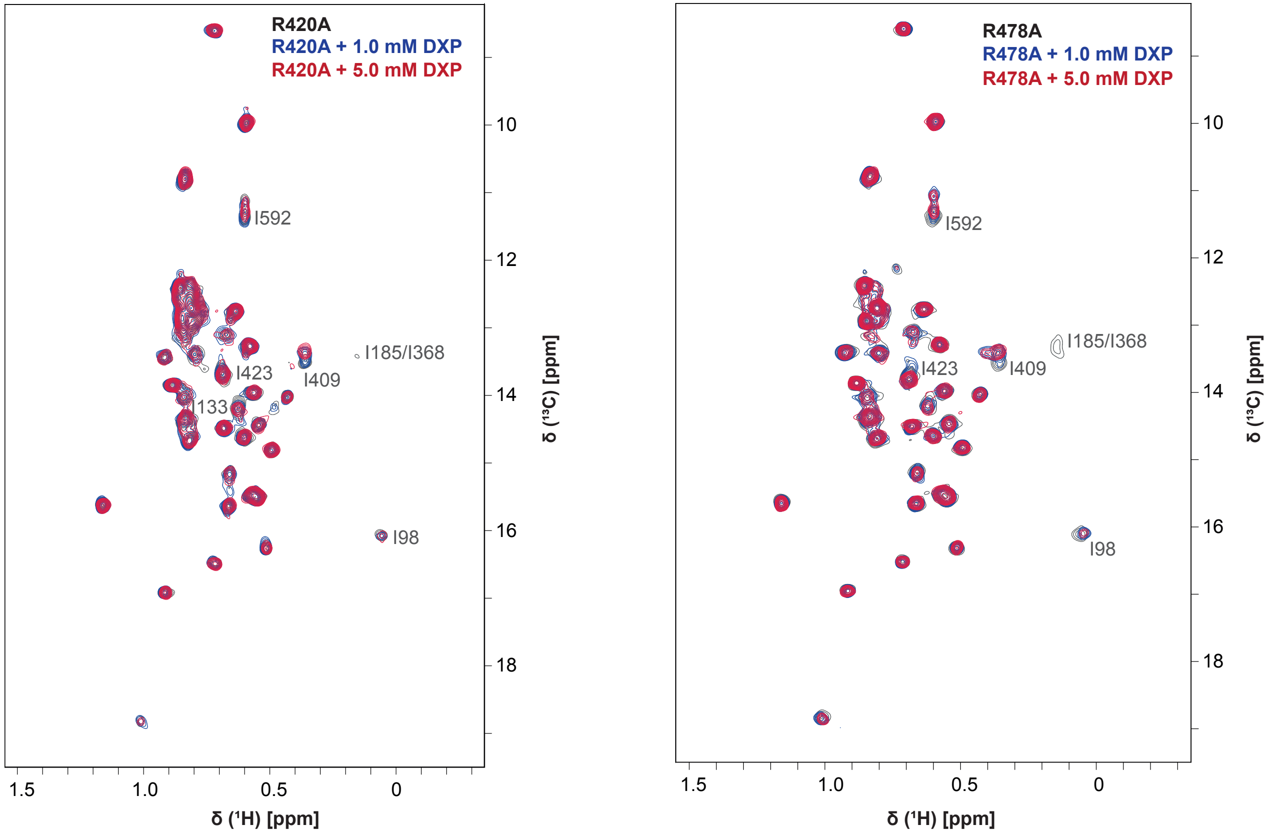


***Figure S16. DXP binding spectra to 50 µM R420A and R478A variants.***

Arginine-to-alanine substitution significantly alters DXP binding properties: only minimal perturbations are observed at residues I409 and I593 at a DXP concentration of 10 mM.

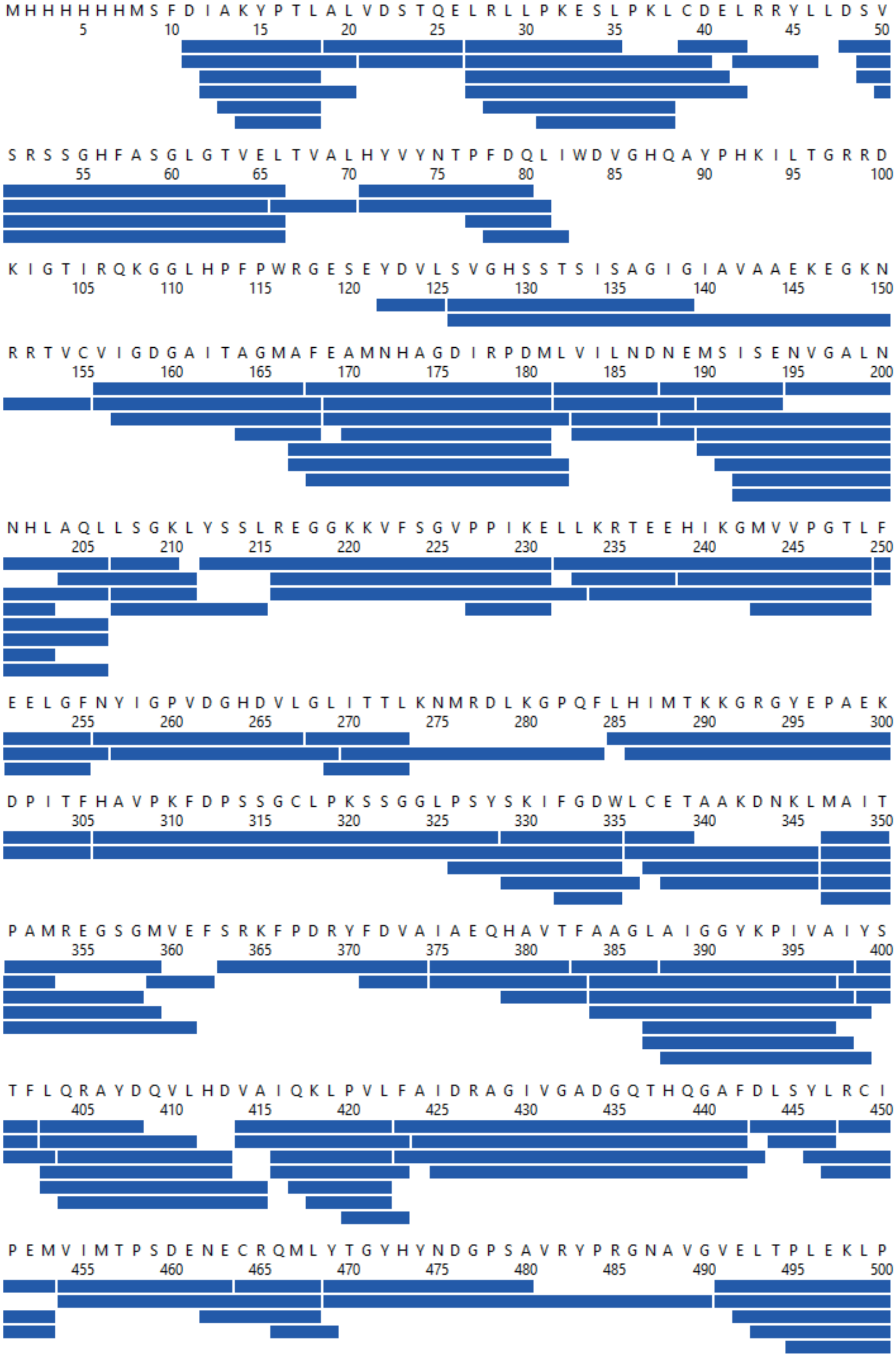

M H H H H H H M S F D I A K Y P T L A L V D S T Q E L R L L P K E S L P K L C D E L R R Y L L D S V
5 10 15 20 25 30 35 40 45 50
S R S S G H F A S G L G T V E L T V A L H Y V Y N T P F D Q L I W D V G H Q A Y P H K I L T G R R D
55 60 65 70 75 80 85 90 95 100
K I G T I R Q K G G L H P F P W R G E S E Y D V L S V G H S S T S I S A G I G I A V A A E K E G K N
105 110 115 120 125 130 135 140 145 150
R R T V C V I G D G A I T A G M A F E A M N H A G D I R P D M L V I L N D N E M S I S E N V G A L N
155 160 165 170 175 180 185 190 195 200
N H L A Q L L S G K L Y S S L R E G G K K V F S G V P P I K E L L K R T E E H I K G M V V P G T L F
205 210 215 220 225 230 235 240 245 250
E E L G F N Y I G P V D G H D V L G L I T T L K N M R D L K G P Q F L H I M T K K G R G Y E P A E K
255 260 265 270 275 280 285 290 295 300
D P I T F H A V P K F D P S S G C L P K S S G G L P S Y S K I F G D W L C E T A A K D N K L M A I T
305 310 315 320 325 330 335 340 345 350
P A M R E G S G M V E F S R K F P D R Y F D V A I A E Q H A V T F A A G L A I G G Y K P I V A I Y S
355 360 365 370 375 380 385 390 395 400
T F L Q R A Y D Q V L H D V A I Q K L P V L F A I D R A G I V G A D G Q T H Q G A F D L S Y L R C I
405 410 415 420 425 430 435 440 445 450
P E M V I M T P S D E N E C R Q M L Y T G Y H Y N D G P S A V R Y P R G N A V G V E L T P L E K L P
455 460 465 470 475 480 485 490 495 500

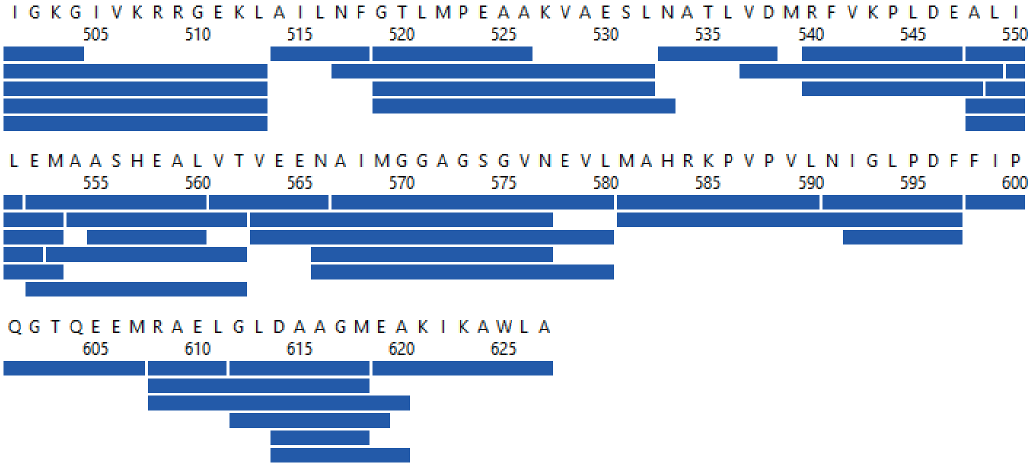



Total 180 Peptides, 92.0% Coverage, 3.31 Redundancy

***Figure S17. Sequence coverage map of E. coli DXS WT in HDX-MS experiments.***

As outlined in the methods, proteolytic digestion optimization was performed using 10 µM apo-protein in triplicate. Coverage maps were compiled using DynamX 3.0.0.

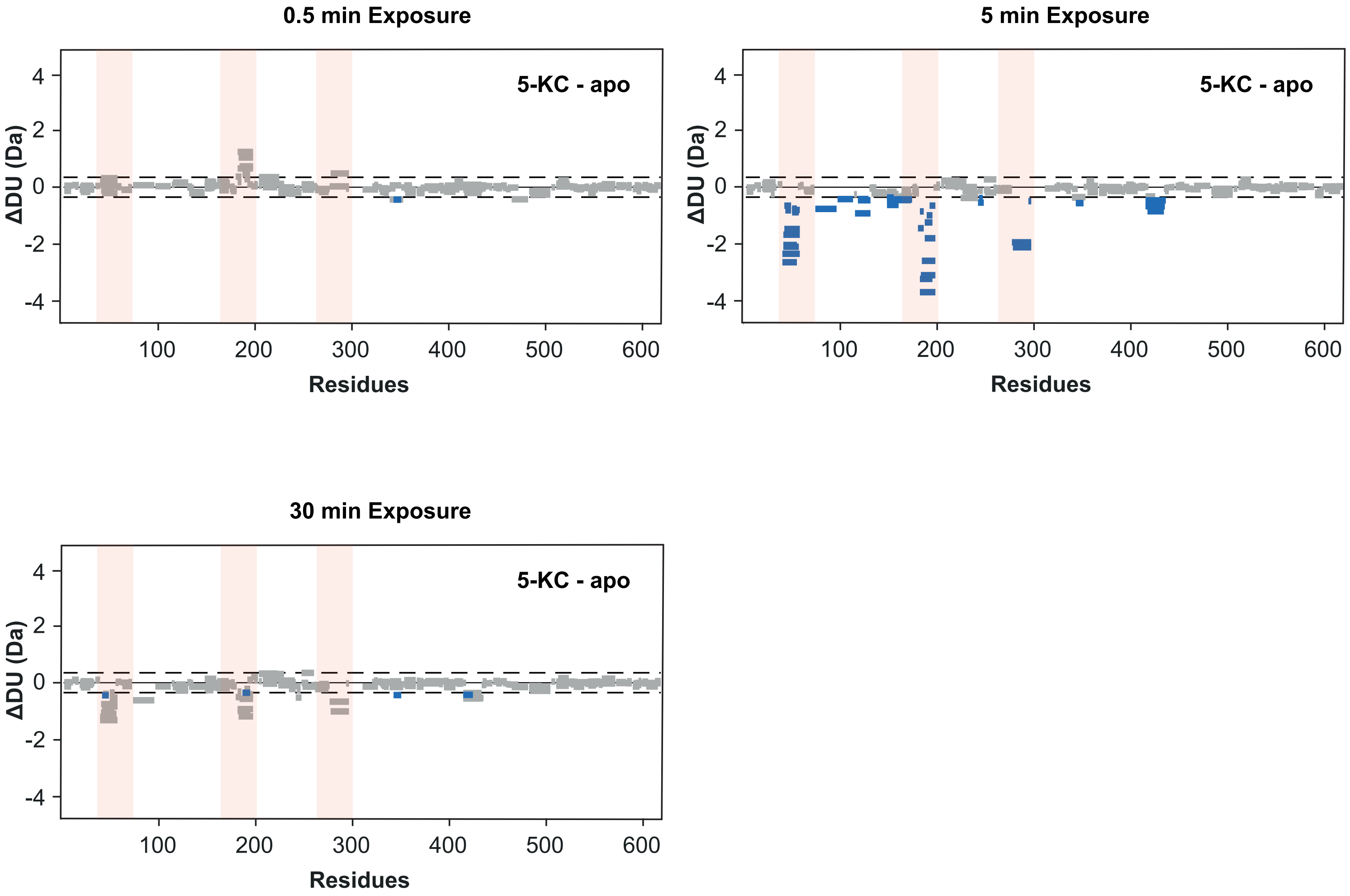


***Figure S18. Woods plot of 5-KC at three time points in HDX-MS experiments.***

Statistical significance was assessed using Deuteros 2.0 (hybrid, $p < 0.02$). Peptides exhibiting significant protection or deprotection were highlighted in blue or red, respectively. 5-KC displayed a significant protection effect at 5 min time point.

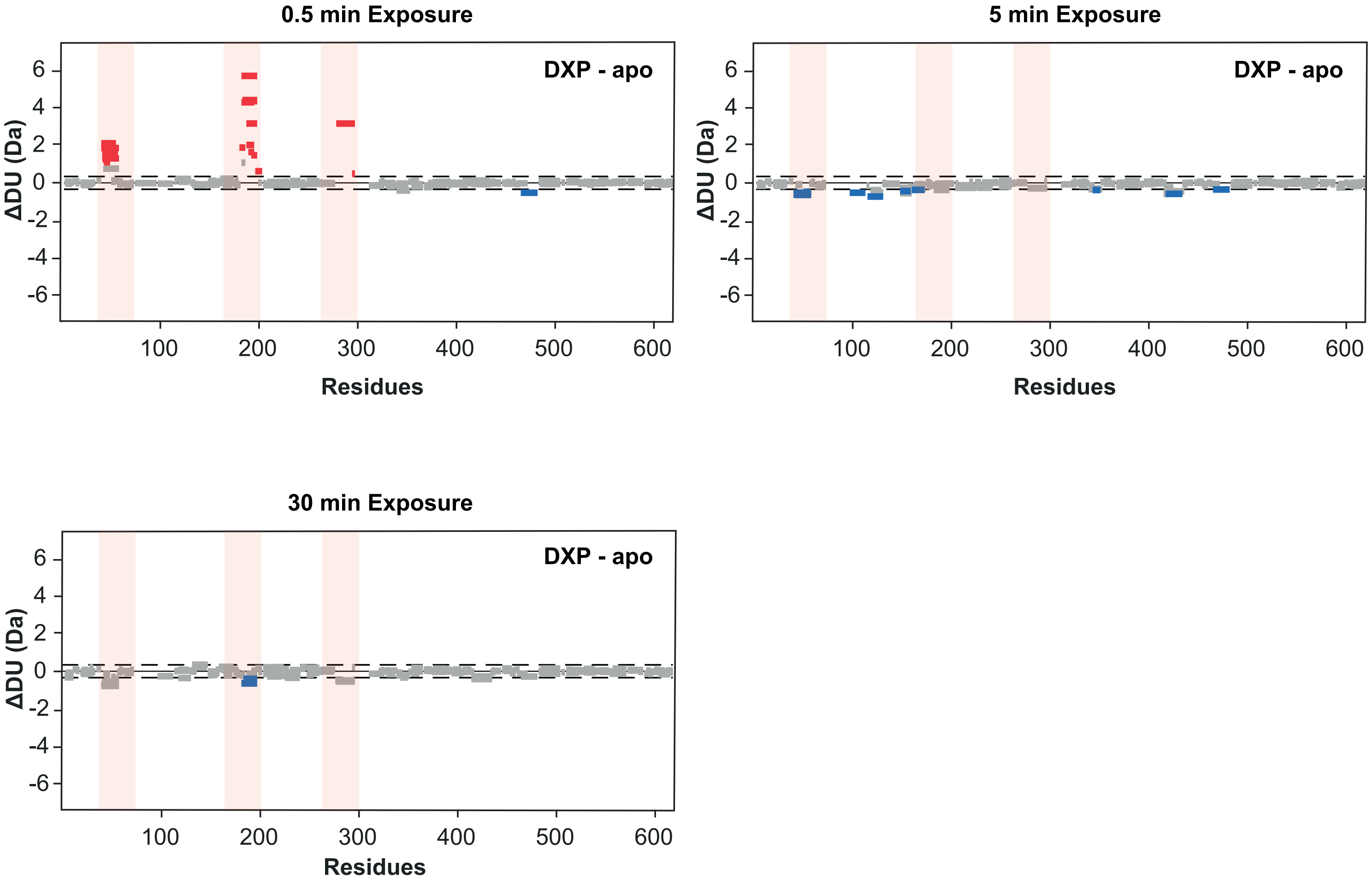


***Figure S19. Woods plot of DXP at three time points in HDX-MS experiments.***

Statistical significance was assessed using Deuteros 2.0 (hybrid, $p < 0.02$). Peptides exhibiting significant protection or deprotection were highlighted in blue or red, respectively. DXP displayed a significant deprotection effect at 30 sec time point.

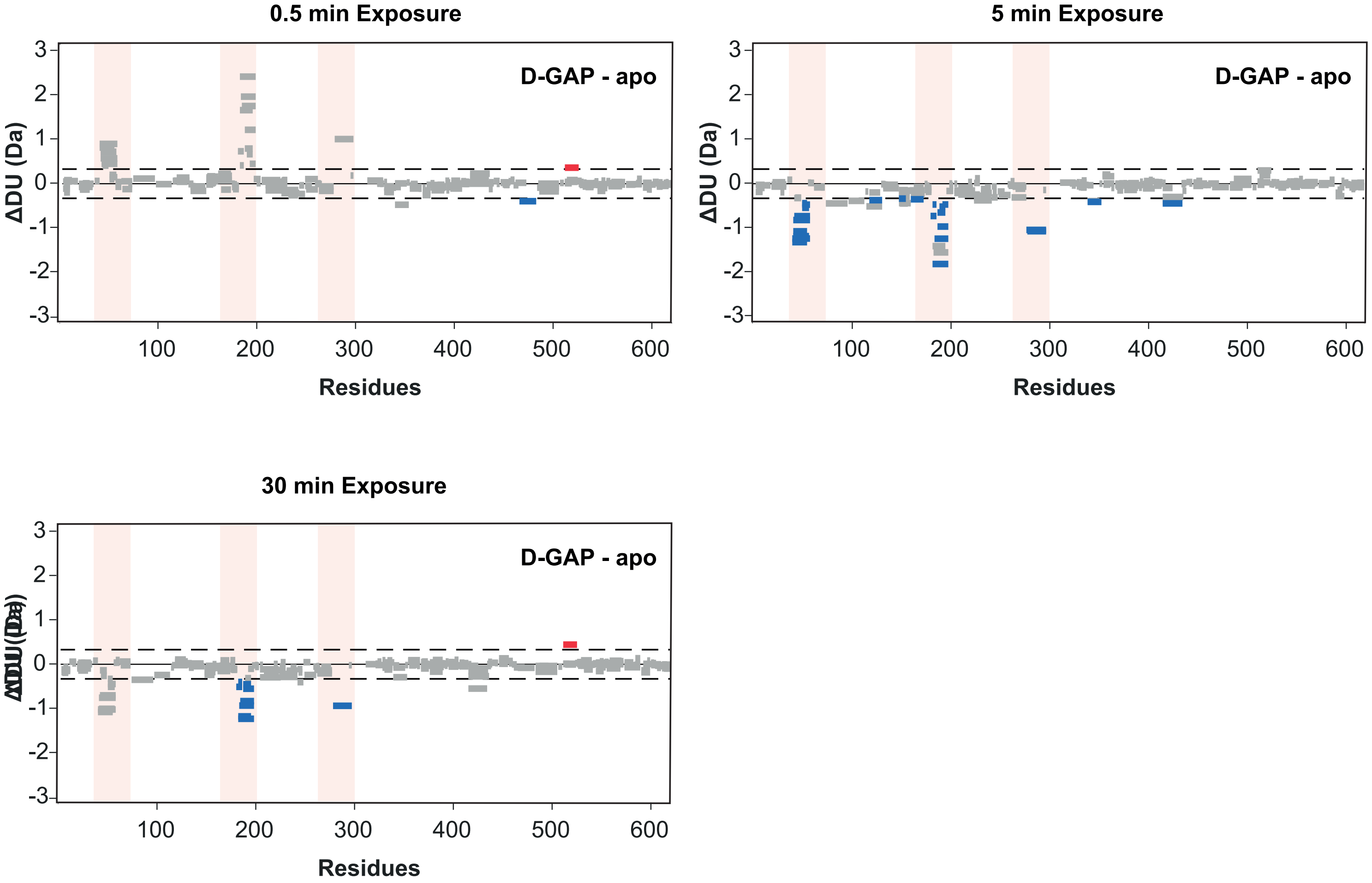



***Figure S20. Woods plot of D-GAP at three time points in HDX-MS experiments.***

Statistical significance was assessed using Deuteros 2.0 (hybrid, $p < 0.02$). Peptides exhibiting significant protection or deprotection were highlighted in blue or red, respectively. D-GAP exhibited a deprotection effect at the 30 s time point followed by significant protection at subsequent time points. (Note: Due to high variance in the 30 s MAP dataset, statistical significance between MAP and apo states was not reached; however, absolute uptake differences in the three highlighted regions were greater than 1 Da, and the deprotection effect of D-GAP aligns with previous findings (1) ).

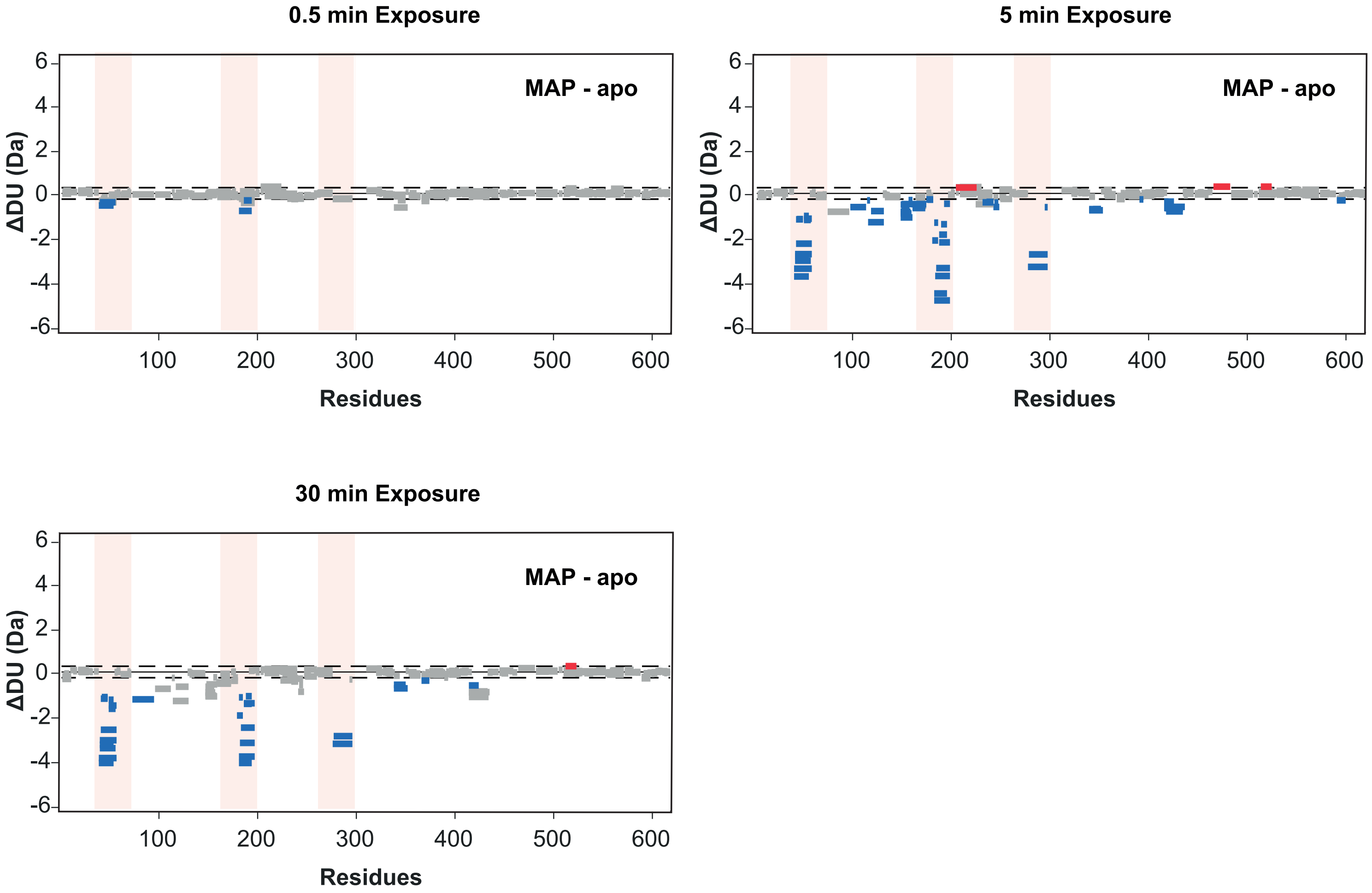


***Figure S21. Woods plot of MAP at three time points in HDX-MS experiments.***

Statistical significance was assessed using Deuteros 2.0 (hybrid, $p < 0.02$). Peptides exhibiting significant protection or deprotection were highlighted in blue or red, respectively. MAP showed significant protection effects at 5- and 30-min time points.

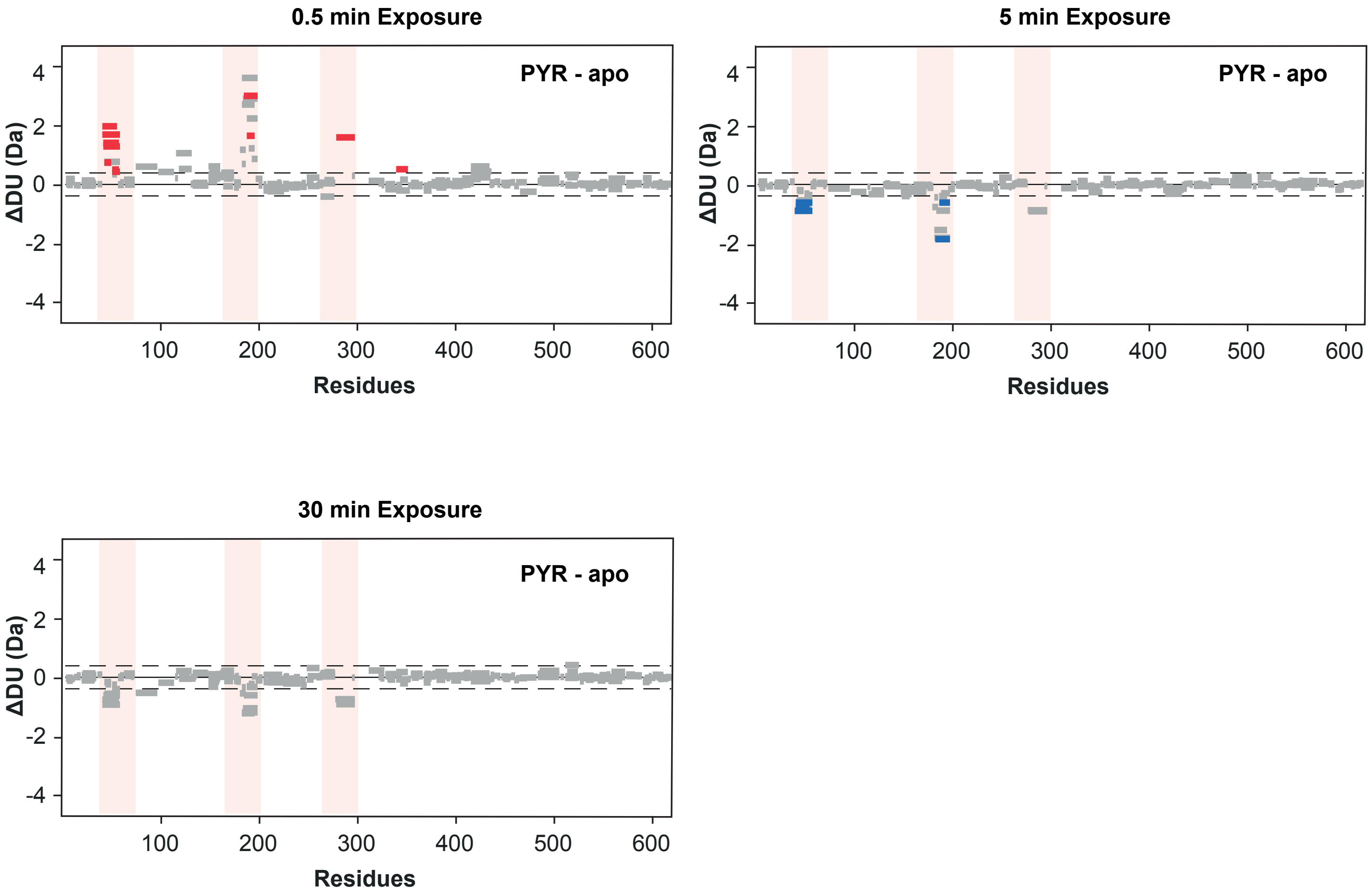


***Figure S22. Woods plot of pyruvate at three time points in HDX-MS experiments.***

Statistical significance was assessed using Deuteros 2.0 (hybrid, $p < 0.02$). Peptides exhibiting significant protection or deprotection were highlighted in blue or red, respectively. Pyruvate showed a deprotection effect at 30 sec time point and significant protection effect at 5 min time point.

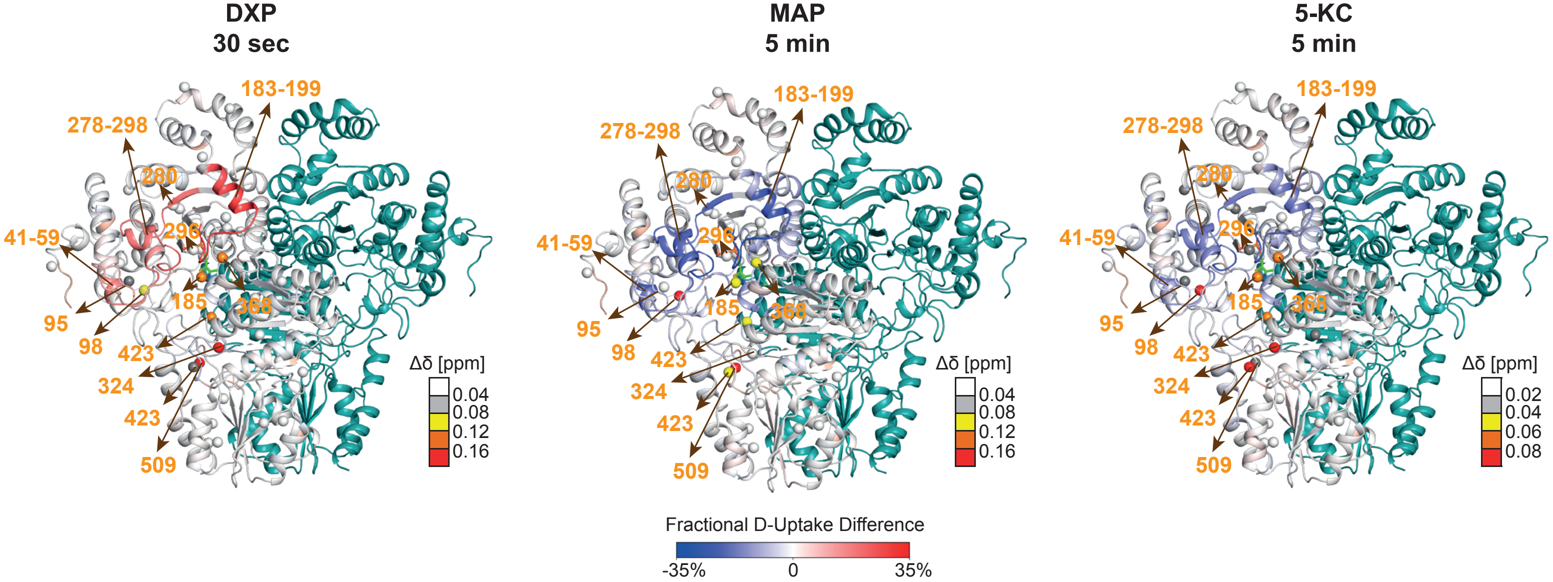


***Figure S23. NMR CSP and differential HDX data for DXP, MAP, and 5-KC mapped onto E. coli DXS structure.***

Differential HDX uptake was mapped onto one subunit of the DXS structure, and NMR chemical shift perturbations were mapped onto the $\delta_1$-methyl groups of isoleucine residues in the same subunit. The other subunit was coloured in cyan. Deuterium uptake differences localized primarily to active-site loops (residues 41–59, 183–199, and 278–298), consistent with the NMR perturbation data. DXP and 5-KC induced prominent CSPs at I324, whereas MAP, D-GAP, and pyruvate did not.

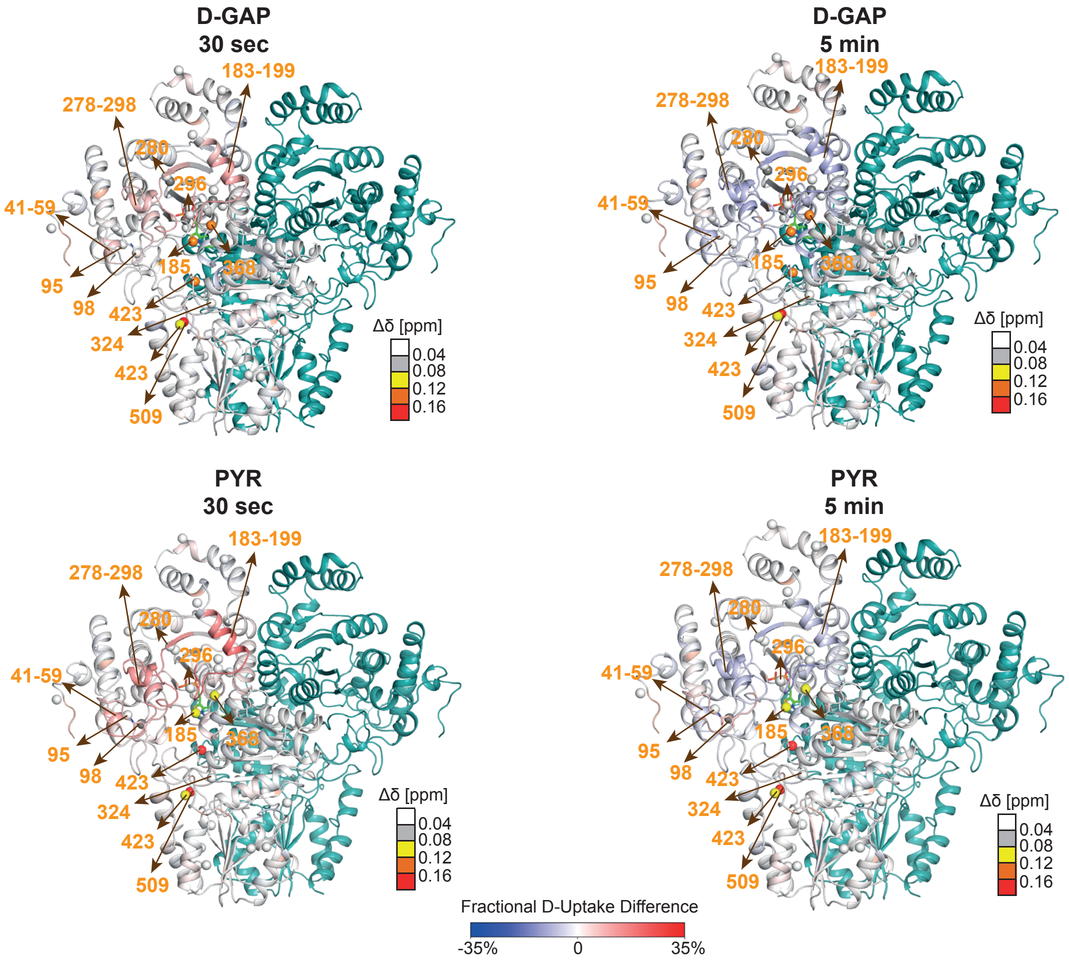



***Figure S24. NMR CSP and differential HDX data for D-GAP and pyruvate mapped on E. coli DXS structure.***

Differential HDX uptake was mapped onto one subunit of the DXS structure, and NMR chemical shift perturbations were mapped onto the $\delta 1$-methyl groups of isoleucine residues in the same subunit. The other subunit is coloured in cyan. Pyruvate and D-GAP induced deprotection effects at early time point and protection effects at 5 min time point.

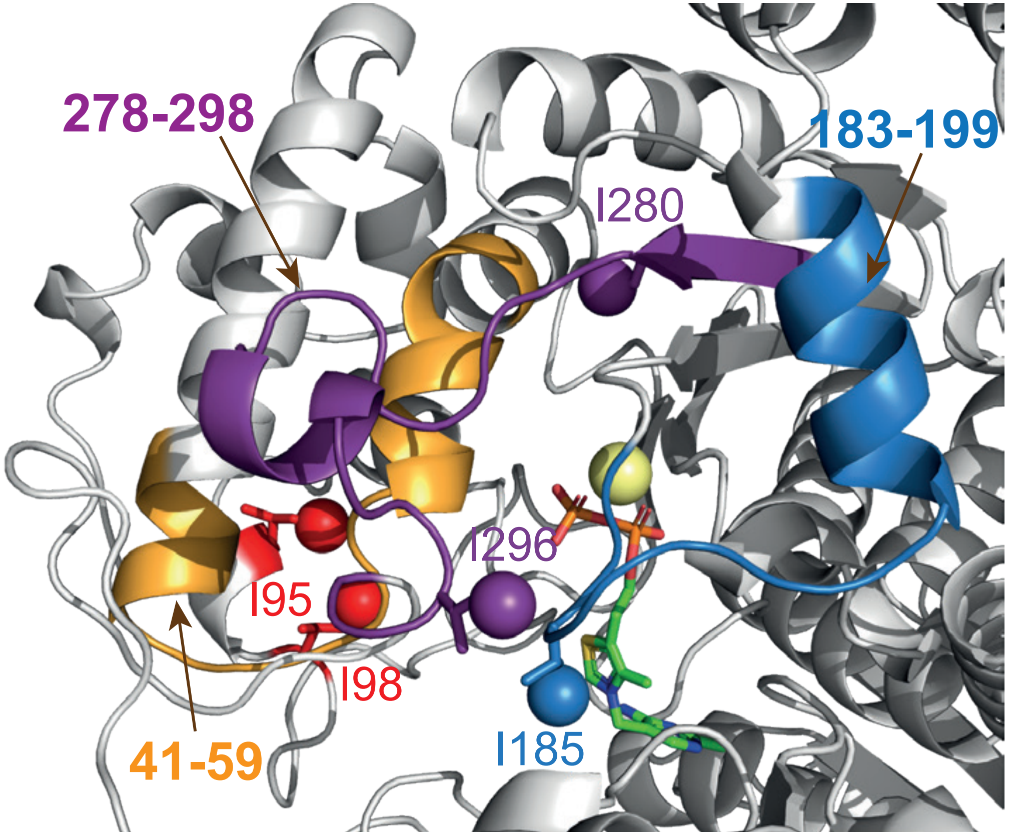



***Figure S25. NMR probes proximal to three EX1/EX2 exchange regions resolved by HDX-MS.***

Three EX1/EX2 exchange regions resolved by HDX-MS are coloured orange (41–59), blue (183–199), and purple (278–298). Ile residues within these segments are shown as sticks with their $\delta_1$-methyl carbons rendered as spheres; I95 and I98 (adjacent to region 41–59) are coloured red, while all other Ile residues match their respective host regions. TPP and $Mg^{2+}$ are coloured green and light yellow, respectively.

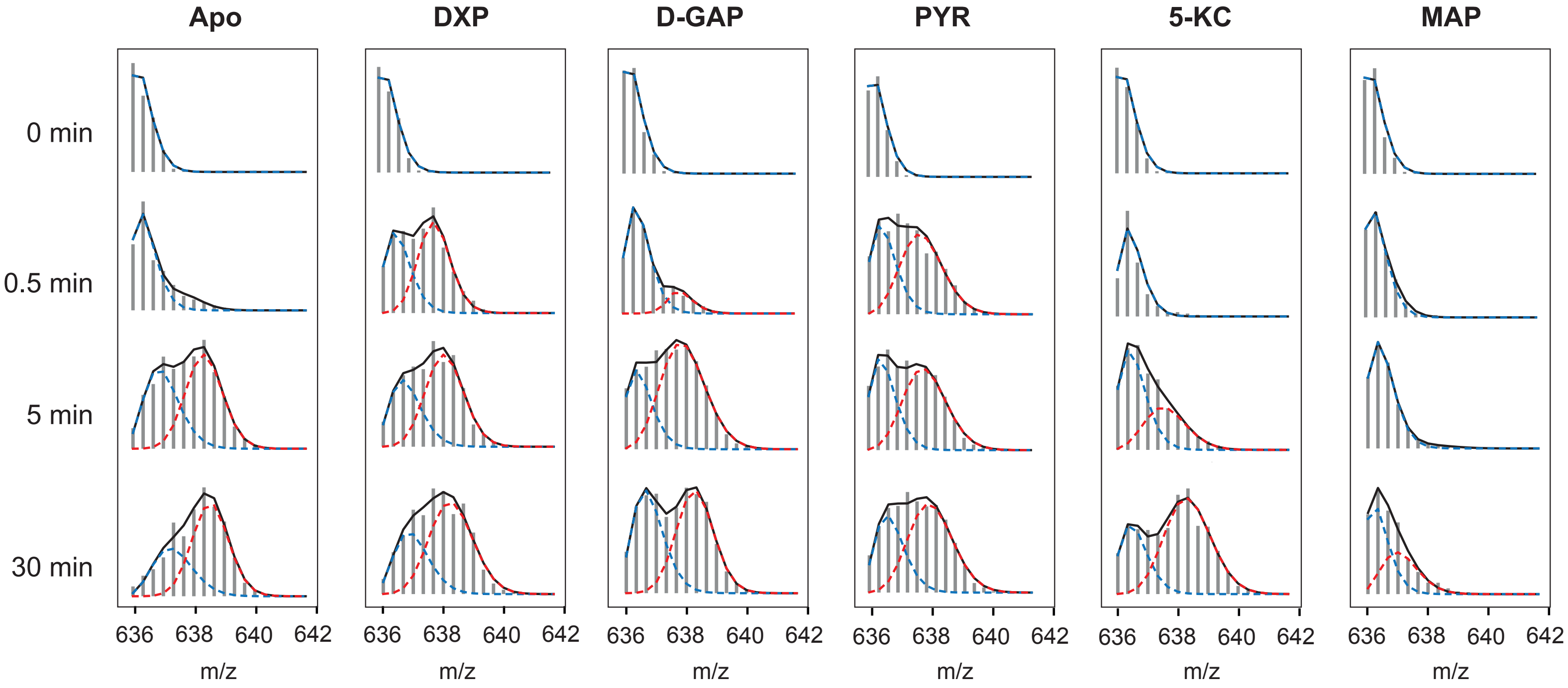


***Figure S26. Bimodal deuterium uptake distributions of active site loop 41-59.***

Similar to loop 183-199, loop 41–59 exhibited mixed EX1/EX2 behaviour in the HDX-MS experiments (representative of three replicates), indicating the presence of both a structured closed conformation with local fluctuations and a disordered open conformation in solution. Deconvolution of mass spectra was performed using pyHXExpress. DXP increased the population of the second isotopic cluster, corresponding to higher deuterium uptake, consistent with stabilization of an open state that promotes product release. In contrast, the inhibitors MAP and 5-KC reduced accumulation of the second cluster, indicating that both compounds trap the enzyme in a closed conformation. 5-KC showed a relatively weaker protection effect than MAP, as MAP still exhibited a profound effect at the last timepoint. Substrates pyruvate and D-GAP induced an open conformation at early time points (30 s), but a closed conformation at later time points (5 min and 30 min), reflecting the combined effects of conformational cycling and ligand binding during catalysis.

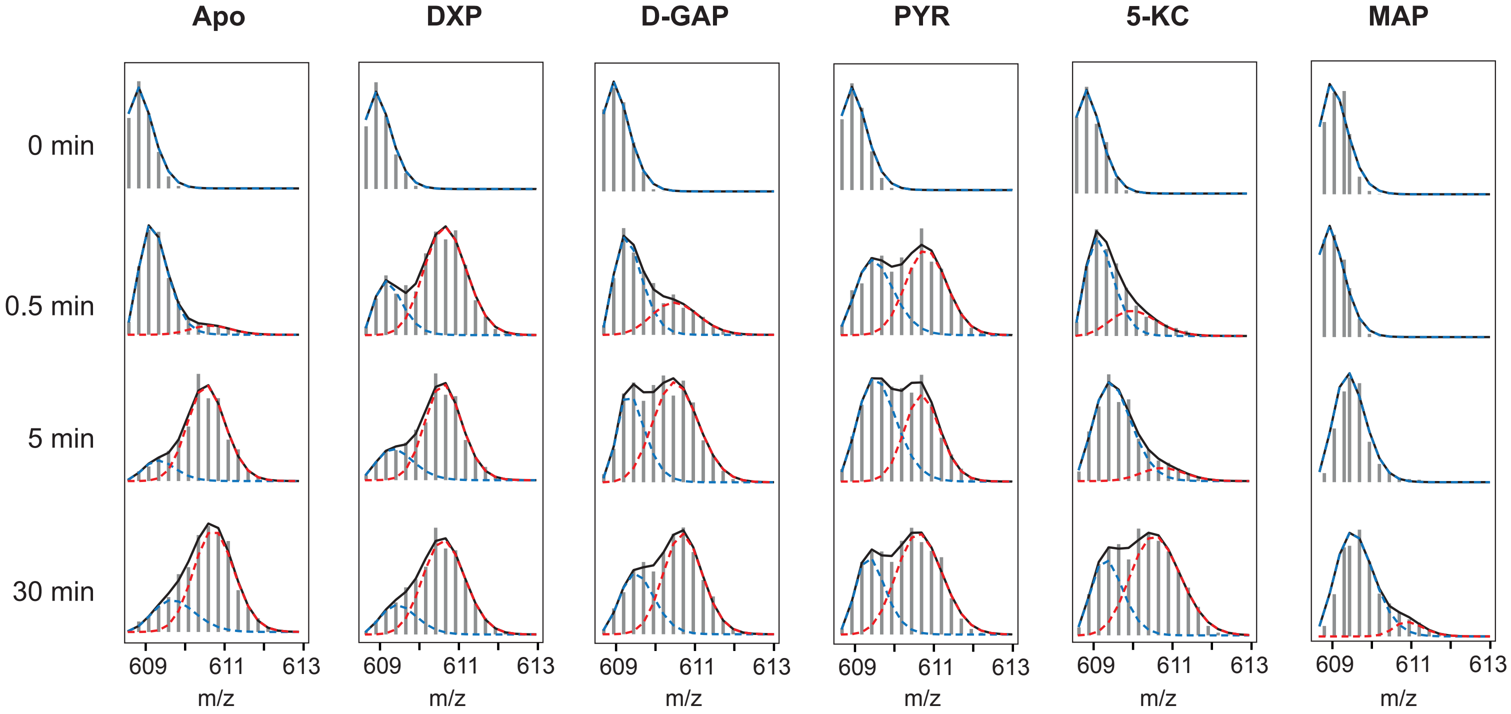


***Figure S27. Bimodal deuterium uptake distributions of active site loop 278-298.***

Similar to loops 181-199 and 41-59, loop 278-298 exhibited mixed EX1/EX2 behaviour in the HDX-MS experiments (representative of three replicates), indicating the presence of both a structured closed conformation with local fluctuations and a disordered open conformation in solution. Deconvolution of mass spectra was performed using pyHXExpress. DXP increased the population of the second isotopic cluster, corresponding to higher deuterium uptake, consistent with stabilization of an open state that promotes product release. In contrast, the inhibitors MAP and 5-KC reduced accumulation of the second cluster, indicating that both compounds trap the enzyme in a closed conformation. 5-KC showed a relatively weaker protection effect than MAP, as MAP still exhibited a profound effect at the last timepoint. Substrates pyruvate and D-GAP induced an open conformation at early time points (30 s), but a closed conformation at later time points (5 min and 30 min), reflecting the combined effects of conformational cycling and ligand binding during catalysis.

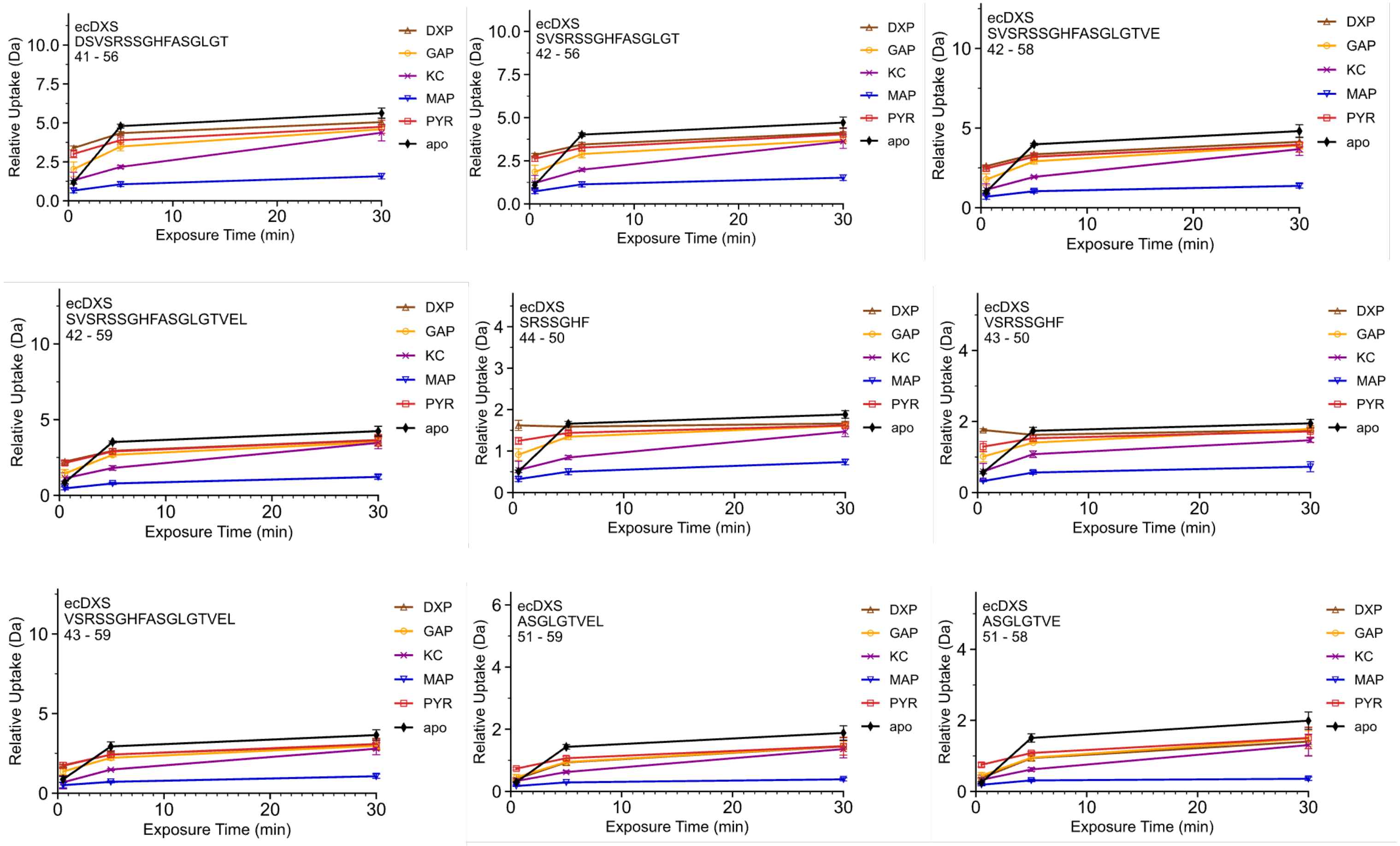


***Figure S28. HDX uptake curves for peptides spanning residues 41 to 59.***

Data are presented as mean values ± SD, where error bars represent the standard deviation. Each measurement is based on three technical replicates (n = 3). Substrate and product engagement resulted in markedly increased deuterium incorporation, approaching near-maximal levels, within peptides 43–50 and 44–50 at the earliest time point. By contrast, peptides 51–58 and 51–59 exhibited no initial differences among the D-GAP-bound, DXP-bound, and apo states, but displayed significant protection at subsequent time points.

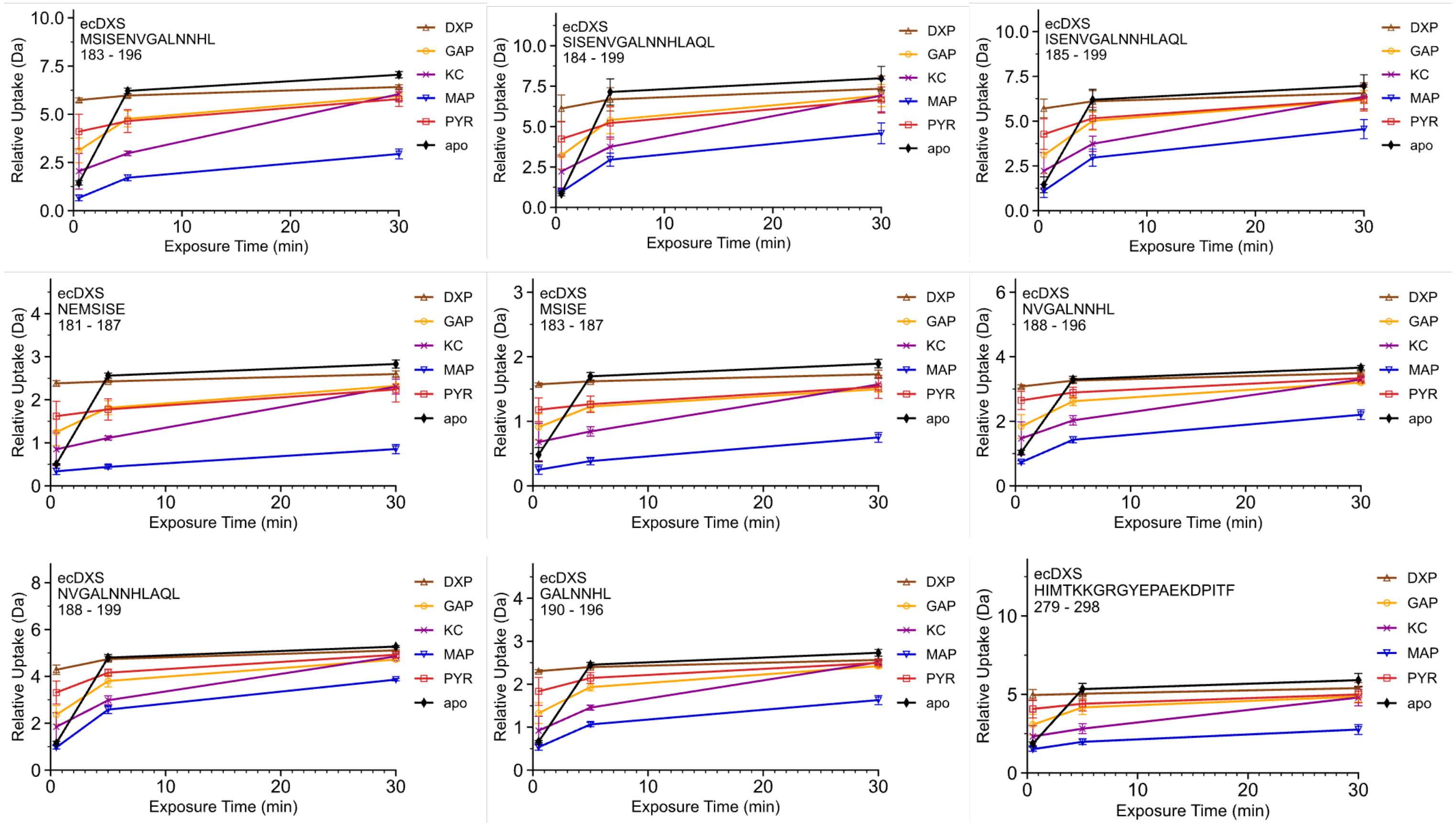


***Figure S29. HDX uptake curves for peptides spanning residues 183–199 and 278–298.***

Data are presented as mean values ± SD, where error bars represent the standard deviation. Each measurement is based on three technical replicates (n = 3). Pyruvate, D-GAP, and 5-KC elicited uniform dual structural responses across all peptides spanning residues 183–199 as well as 278–298, preventing the localization of protection or deprotection to specific sub-regions or individual residues.
